# Our Losses, Your Gain: GPU-powered contrastive learning protocols to dissect chemical space

**DOI:** 10.64898/2026.12.16.774526

**Authors:** Ignacio Pickering, Akash Surendran, Sivan Pushpagiri, Maria Nicos Alain Pasaylo, Ramón Alain Miranda-Quintana

**Author notes:** These authors contributed equally (Ignacio Pickering, Akash Surendran).

## Abstract

Molecular fingerprints are arguably the most widely used molecular representation method in cheminformatics, but they are sparse, high-dimensional, and cannot be easily inverted, which makes them inconvenient as chemical space coordinates. A set of continuous, invertible coordinates would support many applications, such as molecule interpolation and property optimization. Autoencoders trained on SMILES strings are a natural way to provide this continuous and invertible alternative, but a reconstruction objective alone does not organize the resulting latent space, so structurally similar molecules are not guaranteed to be neighbors. Contrastive learning addresses this, but with a high cost, since established supervised contrastive methods require *O*(*B*^2^) time and memory for a batch of *B* samples, and need costly data augmentation methods and hand-tuned labeling procedures. Here, we propose an approach that bypasses these bottlenecks, through the use of specially constructed loss terms and a distinct weak supervision method. First, we introduce the N-ary MSD loss, which contrasts whole label groups through their sums, instead of comparing every pair of samples, reducing the algorithmic complexity to *O*(*B*) on batch samples in certain regimes. Second, we replace explicit construction of labeled examples by BitBIRCH Cluster Weak Supervision (BBCWS), which assigns labels in *O*(*N*) time by clustering fingerprints directly, and which together with the N-ary MSD loss, reproduces the latent-space structure obtained by other labeling procedures. Finally, we introduce a Tanimoto weight that biases dissimilar pairs of fingerprints apart, which increases the Spearman rank correlation of the latent representations with respect to established contrastive approaches. All these methods are implemented in the open-source `NaryCL` package.

## 1 Introduction

Finding molecular representations that faithfully reproduce the structure of chemical space has been a longstanding challenge in cheminformatics.[1–3] Molecular graphs are often represented as SMILES [4] strings, sequences of characters that encode the connectivity (colloquially, the “topology”) and atom types of small molecules. Mapping these labeled graphs into a space more friendly to mathematical manipulation is generally done through a non-invertible transform that converts them into molecular fingerprints, binary or integer (“count” fingerprints) sequences that capture local structure. Some examples include substructure keys (such as MACCS [5]), circular environments (such as ECFPs [6]), and atom-pair-based (such as MAP4 [7]). Binary fingerprints are almost always compared with the Tanimoto similarity.[8–10]

Molecular fingerprints have found many uses in cheminformatics applications,[11–13] including virtual screening, diversity selection, and the quantification of how compound libraries grow over time.[14] They have established themselves as the go-to representation for exploring the diversity and structure of large compound libraries, but they also suffer from many shortcomings that make them unattractive as a general representation of chemical space.

First, the mapping from a structure to a chemical fingerprint is not injective, and therefore not uniquely reversible: many structures are associated with the same fingerprint. This means that any operation in fingerprint space that produces a new fingerprint cannot be mapped back to a single molecule. Binary fingerprint space also has little structure. It is not a vector space, so additions, scalings, averaging, and interpolations between fingerprints have no simple physical meaning. Furthermore, fingerprints represent only molecular graph information, while other physico-chemical properties that arise from the electronic structure are not explicitly encoded in molecular graphs. This manifests in phenomena such as “activity cliffs”, where molecules with highly similar molecular graphs (and thus similar fingerprints) have very different molecular properties.[15–18] Finally, fingerprints typically require a large number of bits to represent molecules accurately, which means they are high-dimensional (typically 2048-dimensional, although other powers of two are sometimes chosen). Coupled with their sparsity, this makes them hard to use as input features for downstream models.

To tackle these issues, we can represent chemical space as a real vector space, a “latent chemical space”. An invertible mapping into such a space would enable applications such as gradient-based optimization directly in representation space, analogue search by latent space interpolation and neighborhood sampling. The continuous nature of the representations would make property prediction through projection-head fitting straightforward. Additionally, real vector representations remain highly informative even when restricted to a low number of dimensions,[19–21] which makes them useful for visualization. By constraining this continuous representation space to lie in a hypersphere, its geometry becomes analogous to that of binary fingerprints, which are also restricted to this manifold.[22] Although the Tanimoto distance is not a metric in this continuous space,[23] continuous embeddings can be compared directly using cosine or Euclidean distance in ℝ^*d*^ with comparable rankings.[22, 23]

Multiple approaches have been proposed to learn latent representations of molecules.[20, 24, 25] Sequence-to-sequence [26] and variational [27] autoencoders trained on SMILES,[20, 24] or directly on molecular graphs,[25] learn continuous, invertible embeddings, and large masked or causal language models can produce representations that transfer well to property prediction.[28, 29]

However, a reconstruction objective alone does not guarantee that the latent space is organized in a chemically meaningful way, and structurally similar molecules are not necessarily neighbors. Contrastive learning [30–33] addresses this by explicitly biasing the geometry of the latent space: embeddings of samples that share a label (positives) are pulled together, while the remaining samples are pushed apart. The idea can be formulated over pairs, triplets and then tuples of several negatives simultaneously,[34, 35] and it has been applied to molecular graphs and strings.[19, 33, 36] Most contrastive learning approaches, however, use pairwise comparisons in their loss term and thus scale quadratically.

The SALSA [19] model combined autoencoder reconstruction with a supervised contrastive loss (SupCon), using classes built by applying small mutations to each SMILES string. This approach achieves a chemically organized latent space, but with two practical limitations: it requires generating and labeling mutated analogues of every molecule in the library, and the quadratic cost of its supervised contrastive learning method makes it hard to scale to the large batch sizes where these strategies work best.[30]

In this work we present an improved framework to employ contrastive learning in order to obtain semantically meaningful representations of chemical space that are “organized” in a clear manner. We introduce supervision through an *O*(*N*) fingerprint clustering method, BitBIRCH Cluster Weak Supervision (BBCWS), which enables us to apply the labeling procedure efficiently to industry-scale molecular compound libraries.[37] We also propose the N-ary MSD (NaryMSD) contrastive loss, which is highly scalable and robust to labels with high uncertainty, a common situation when learning molecular representations. This loss is inspired by the N-ary comparison approach,[38–41] which shows that the average of all the pairwise comparisons in a set is recoverable from a single column-wise sum for some cases, and reduces the pairwise stage of the calculation to *O*(*B*) (linear on the batch size) for a fixed number of labels per batch, compared to the *O*(*B*^2^) cost of the established SupCon loss. Finally, we introduce a fingerprint-weighted modification to the losses that can enhance the organization of the latent space with respect to the local graph structure by explicitly biasing pairs of molecules with dissimilar fingerprints toward more distant embeddings. We name this last approach “Tanimoto Weighted” `NaryMSD` or `NaryMSD-TW` for short. We report also the application of Tanimoto weights to the SupCon loss. All methods are implemented in the open-source package NaryCL, available at https://github.com/mqcomplab/narycl.

## 2 Methods

In this work we follow a simple pipeline, with four parts: (i) a set of “anchor” molecules; (ii) a labeling procedure that establishes which molecules are regarded as similar; (iii) an autoencoder that maps a SMILES string to a latent vector and back; and (iv) a loss function with a reconstruction term, and one or more terms that bias the latent space towards chemically meaningful structure. Our modifications concern (ii) and (iv): we show that the labeling can be obtained from a linear-scaling clustering of fingerprints (BBCWS), and that a contrastive term evaluated over groups (`NaryMSD`), with explicit Tanimoto penalties (`NaryMSD-TW`), is a competitive approach that has advantages compared to established contrastive methods. Fig. 1 shows a schematic summary of the pipeline we use, together with our evaluation process.

**Figure 1.**
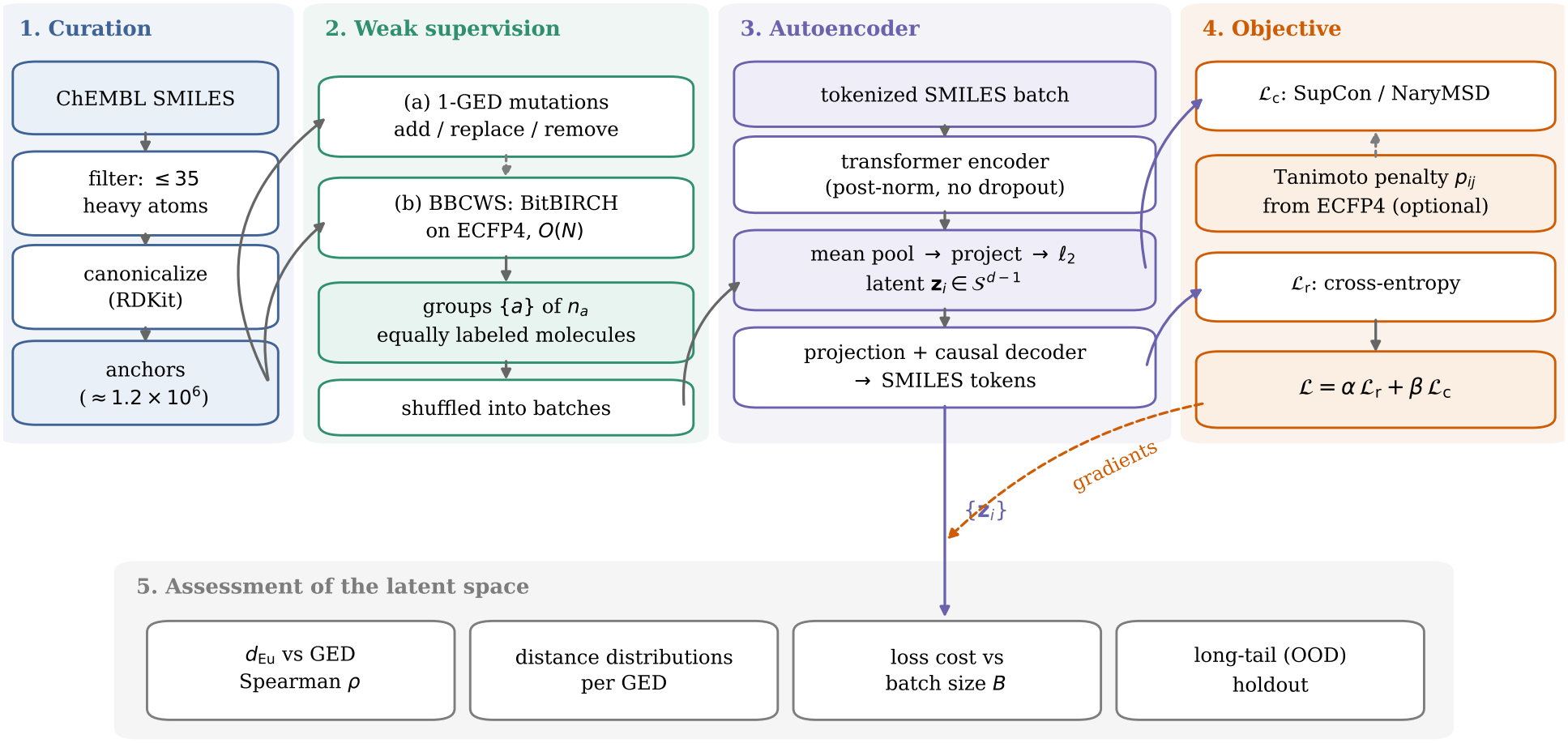
Pipeline summary for the N-ary contrastive learning scheme. Dataset curation is followed by labeling derived either from graph mutations (route a, as in [19]) or from clustering of binary fingerprints (route b, BitBIRCH Cluster Weak Supervision). After labeling, autoencoder models are trained on these data with contrastive and/or reconstruction losses, optionally weighted by the Tanimoto distance between the fingerprints of the compared molecules. Finally, the resulting representations are assessed for latent space organization and decodability.

### 2.1 Dataset Construction and Data Preprocessing

To construct our training dataset, we took ChEMBL23 [42] as a starting point. We pre-processed all the ChEMBL SMILES strings for easier handling by the models.[19] Our curation procedure consists of SMILES canonicalization using RDKit,[43] removal of stereochemical information, and filtering out of SMILES strings with more than 110 characters.[44] Additionally, we discarded SMILES with more than 35 heavy atoms.

The ChEMBL size distribution is highly skewed, with a very long tail towards molecules that have many heavy atoms (Fig. S1^†^ in the ESI). Molecules with more than 35 heavy atoms make up about 16.5% of the full dataset. This procedure ensures a more homogeneous set with fewer outlier strings. Since we avoided training on very long SMILES strings, but our models could still be evaluated on strings in this range, we performed an analysis of the models’ behavior on these out-of-distribution (OOD) samples, which is shown in detail in Section 3.4.

Figs. S1^†^ and S2^†^ in the ESI display the distributions of heavy atoms and SMILES string length, respectively, for the full and the reduced (with SMILES strings of more than 35 heavy atoms removed) datasets, and Table S1^†^ lists the number of molecules, the maximum number of heavy atoms and the maximum SMILES length of both sets. Fig. S3^†^ in the ESI shows the fraction of each element over the total number of heavy atoms in the curated set.

To expand the dataset from the initial 1.2M anchors to 13.2M structures, we performed single-atom substitutions, deletions, and additions to the structures in the initial set, which yielded ten mutants per anchor. These data augmentation procedures are similar to those employed in the SALSA data augmentation pipeline.[19]

### 2.2 Autoencoder model

For the autoencoder model we followed the general architecture of the SALSA [19] model, with a few key modifications. We chose a standard transformer encoder,[45] with pre-layer-normalization [46] layers as the main architecture. We decided to fully omit dropout [47] regularization, since we found no clear gains in any of the metrics considered here. We use GELU activations [48] instead of the ReLU activations [49] of SALSA. A detailed account of the model architecture, with the hyperparameters and the number of parameters of each component, is given in Section 2 and Tables S2 and S3 of the ESI^†^.

In this architecture, token encoding is followed by a bottleneck mean-pooling operation, a linear projection, and a subsequent vector normalization. That is, for a sequence of length *L* and hidden dimension *H*, the ℝ^*L×H*^ output of the encoder is averaged component-wise down to ℝ^*H*^, projected to ℝ^*d*^, and finally normalized, so that every latent vector lies in the unit hypersphere, **z**_*i*_ ∈ *S* ^*d*−1^. This normalized latent vector is the real-valued representation of the molecule in chemical space. Before decoding, the model linearly projects the latent representation into a different high-dimensional vector space (for all models considered in this work, we used 122 dimensions). This representation is the input for a small GPT-like [50] transformer, which autoregressively decodes it into output tokens. To make the autoregressive generation task match the training procedure (where, as is standard, we used teacher-forcing), the decoder was trained with causal masking.[45]

All models presented in this work were trained using the AdamW [51, 52] optimizer, with the default values of (*β*_1_, *β*_2_) = (0.9, 0.999) and *ε* = 10^−8^, and a weight decay factor of 10^−7^. We used a learning rate *η* = 10^−3^, multiplied by a factor of 0.5 after 30 epochs, and a batch size of 400. All models are trained for 60 epochs. Batches use 40 labels with 10 samples each, randomly sampled from each class, irrespective of the labeling procedure, and always including the anchor. We set the loss temperature for the contrastive losses to *τ* = 0.1. Weights use the default PyTorch initialization. All model weights use *bfloat16*.[53] Values are cast to *float32* for the loss operations and for accumulation, to maintain accuracy.

### 2.3 Loss terms

We used a cross-entropy loss for the reconstruction task. For a sequence *σ*_*i*_ of length *T*_*i*_ and its associated latent vector **z**_*i*_, the reconstruction loss is given by

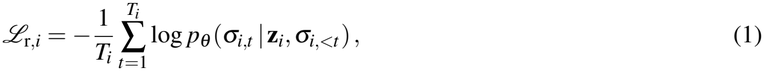

with ℒ_r_ the average of the per-sequence losses over the batch.

We construct the total loss by combining the raw reconstruction term with a contrastive term. The aim of the contrastive task is to organize the latent space representations by steering them towards encoding graph similarity in their neighborhoods. The two terms are combined as a weighted sum

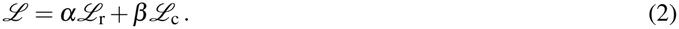

Throughout this work we refer to models trained with only the contrastive term (*α* = 0 and *β* = 1) as Contra, and to models trained with both terms as `R+Contra`. For all the `R+Contra` runs, *α* = *β* = 0.5, providing equal relative weight to both tasks. When the specific contrastive loss used is relevant, we use `R+SupCon, R+NaryMSD, R+SupCon-TW, or R+NaryMSD-TW` respectively to differentiate them (or plain `SupCon, NaryMSD`, etc if the reconstruction term has zero weight).

#### 2.3.1 Supervised contrastive loss

The supervised contrastive loss (SupCon)[32] serves as a baseline for all contrastive experiments, since it is an established approach with well-known behavior:

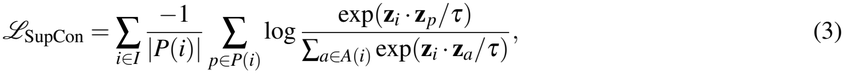

where *P*(*i*) is the set of samples in the batch with the same class label as *i, A*(*i*) is the set of all samples in the batch, *I* is the set of anchors in the batch, **z**_*i*_ are the (normalized) latent space embeddings, and *τ* is the temperature. The denominator of eq. (3) ranges over the whole batch for every anchor, so evaluation needs the full *s*_*i j*_ = **z**_*i*_ · **z** _*j*_*/τ* matrix. As a consequence, both the time and the memory complexity scale as *O*(*B*^2^).

#### 2.3.2 The NaryMSD loss

We propose the N-ary MSD loss (`NaryMSD`), which compares whole label groups rather than treating every example as an independent anchor. The key insight is that a contrastive loss can work efficiently by employing *sums* of pairwise comparisons, which don’t require the pairs themselves. This is the same observation that underpins the extended similarity [38, 39] and iSIM [40] frameworks, where the average of all the pairwise comparisons in a molecule library is recovered (either exactly or as a highly accurate approximation) from a single column-wise sum of the fingerprint matrix, at *O*(*N*) instead of *O*(*N*^2^) cost.

The algorithm is correspondingly simple. For each group label *a*, let *n*_*a*_ be the number of examples with that label, and let

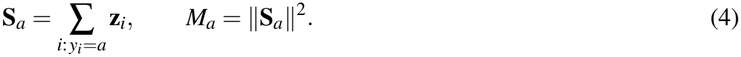

Since the embeddings are normalized, expanding the square gives

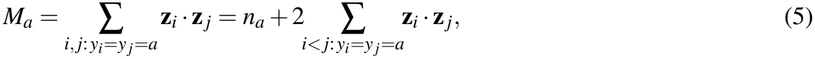

that is, the *n*_*a*_(*n*_*a*_ − 1)*/*2 intra-group comparisons are all contained in a single vector sum. The self score of group *a* (the “attractive” term) is

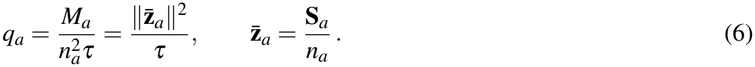

Using the relation ∥**z**_*i*_ − **z** _*j*_∥^2^ = 2 − 2 **z**_*i*_ ·**z** _*j*_ together with eq. (5), we obtain the exact identity

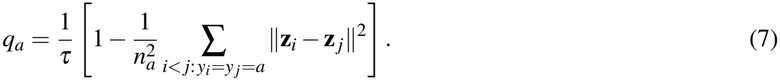

In other words, maximizing *q*_*a*_ is equivalent to minimizing the mean square deviation of the group, which is where this loss takes its name.

We employ the same approach to derive the “repulsive” term. For two different labels *a* and *b*, the cross term comes from the sum of the two group vectors,

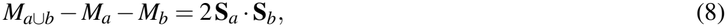

(where *M*_*a*∪*b*_ = |**S**_*a*_ + **S**_*b*_|^2^) so that, after normalization, the pair score is the comparison of the two group means,

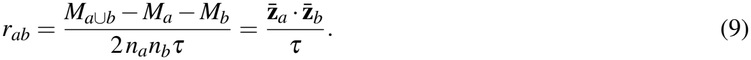

Taking a log-sum-exp [54] over the sample scores, the final loss is

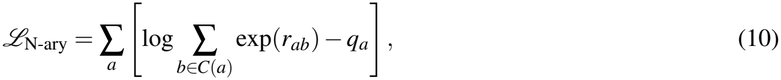

where *C*(*a*) is the set of sample labels of group *a*.

The scaling analysis is straightforward. Building every **S**_*a*_ is linear in the batch size, *O*(*Bd*) for *d*-dimensional embeddings, the self scores cost *O*(*Gd*) for *G* groups, and the sample scores cost *O*(*G*^2^*d*) if every group is contrasted against every other one. Since *G* = *B/n* for groups of a fixed number of molecules *n*, the pairwise calculation is reduced by a factor of *n*^2^ with respect to SupCon, and the loss becomes linear in *B* if the number of labels per batch is fixed (or, more generally, if the number of examples per label in a batch is bounded).

#### 2.3.3 Tanimoto weighted losses

Both losses discussed above indirectly compare molecules only through their embeddings. We extend them with a fingerprint-derived term added to each score, which directly penalizes disagreements in local graph similarity, as measured by the Tanimoto similarity.

For fingerprints **f**_*i*_ and **f** _*j*_ we calculate the Tanimoto similarity

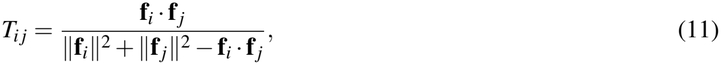

which for binary fingerprints is the familiar *a/*(*a* + *b* + *c*), where *a* is the number of on-bits shared by both fingerprints, and *b* and *c* are the numbers of on-bits present only in **f**_*i*_ and only in **f** _*j*_, respectively. From the corresponding Tanimoto distance *m*_*i j*_ = 1 −*T*_*i j*_ we build the penalty term

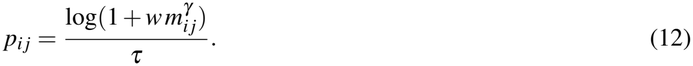

The `SupCon` loss then receives *s*_*i j*_ + *p*_*i j*_ in place of each logit *s*_*i j*_, and the `NaryMSD` loss receives *r*_*ab*_ + *p*_*ab*_ in place of *r*_*ab*_ in eq. (9). For the calculation of the group level *m*_*ab*_, the anchor fingerprint corresponding to labels *a* and *b* is used. Notice that *p*_*i j*_ ≥ 0, and that it vanishes if and only if the two fingerprints are identical, so this penalty increases the contribution of a pair to the softmax denominator. That is, fingerprint-dissimilar molecules are pushed further apart, while no pair is ever pulled together by this term.

The parameter *w* (strictly positive) controls the strength of the effect and *γ* (set to 2 throughout) is the exponent that controls how strongly large Tanimoto distance values contribute. We refer to the resulting variants as `SupCon-TW` and `NaryMSD-TW`. The specific Tanimoto weight *w* used in our experiments varies for each case, and we report it every time it is used.

### 2.4 Computational details

For all workflows we employ an NVIDIA B200 GPU, running on an HPC node with 4 CPU cores and 100 GiB of RAM. The `NaryCL` code (N-ary Contrastive Learning), developed for this work and used for all computational experiments and examples, is open-source and available at https://github.com/mqcomplab/narycl.

All fingerprints are of the ECFP4 [6] kind, using 2048 binary features, and were calculated using the `RDKit` [43] library. The `bblean` [37] library was used to perform `BitBIRCH` [55, 56] clustering for all the cluster-supervision experiments.

All autoencoder models were implemented in `PyTorch`.[57] The timing benchmarks were run both in eager mode and with the `torch.compile graph` compiler (using the reduce-overhead option, which compiles into CUDA graphs [58] if possible, on PyTorch 2.13).[59]

Latent spaces are assessed over a test set of 5000 anchors. Each anchor is associated with a sequence of molecules with an increasing number of mutations *n* ∈ *{*1,…, 5*}*, generated by successive application of single graph edits (an “n-mutant”). We take each of these as a proxy for a molecule with a GED (graph edit distance) to the anchor of size *n*.[19] We use this proxy since the exact GED (the minimum number of graph edits needed to convert between two given graphs) is not computationally tractable for our datasets.[60] In the rest of this article we refer to the number of successive mutations simply as the GED.

We report three Spearman [61] correlations *ρ* between the latent Euclidean distance *d*_Eu_ and the GED. The per-anchor *ρ* is computed over the five n-mutants of each anchor and averaged over the 5000 anchors. We track this first metric over training, and report also *ρ*_late_, its average over the last 20% of the training steps. We define the total *ρ*_total_ as a single correlation over all 5 *×* 5000 pairs (anchor, n-mutant). It is harder to score well on, since it also requires distances to be comparable *across* anchors.

## 3 Results and discussion

### 3.1 Computational cost and complexity of the contrastive losses

Before studying the effect of these different loss terms on the latent space, we evaluate their relative cost, which was our initial motivation behind the N-ary form. Fig. 2 shows the mean wall time of a single loss + loss gradient evaluation (`“forward” + “backward”`) as a function of the batch size using random features with *d* = 512.

**Figure 2.**
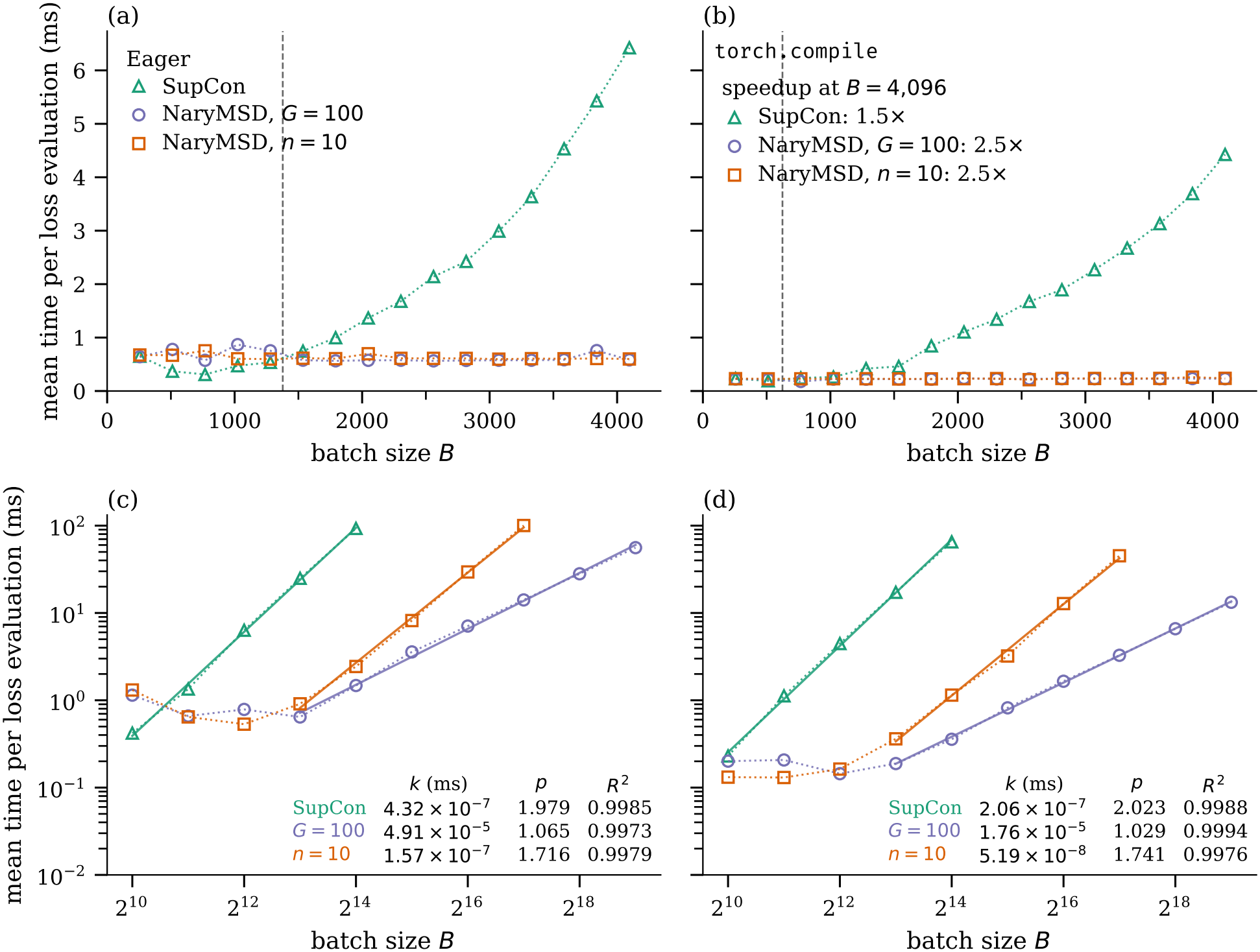
Mean wall time of a single contrastive loss evaluation as a function of the batch size *B*, for the `SupCon` loss (green), and the `NaryMSD` loss with a fixed number of groups *G* = 100 (purple) and with a fixed group size *n* = 10 (orange). Panels (a) and (c) correspond to eager mode, panels (b) and (d) to the same code after `torch.compile`. Panels (a), (b) contain the linear axes for *B* ≤ 4096. The dashed vertical line marks the batch size above which `SupCon` becomes slower than `NaryMSD`. Panels (c), (d) display log-log axes for the large-batch regime, for each loss. Continuous lines are the power law fits *t* = *kB*^*p*^. In all panels, dotted lines are added as a guide to the eye only.

The `NaryMSD` loss is plotted under two different regimes: constant number of labels (*G* = 100) and constant number of examples per label (*n* = 10). These two are equivalent for *B* = 1000, but differ for other sizes. Holding the number of examples per label constant is equivalent to linearly increasing *G*.

Since the losses are evaluated on GPU and isolated from the training workflow, there is significant kernel launch overhead, which makes all losses appear to have almost the same cost up to a batch size with around 1024 samples (in eager mode). The `NaryMSD` loss is much less computationally costly, so the overhead dominates the total cost until much larger batch sizes are reached. As a consequence of this, although in theory the scaling is linear for the *G* = 100 case and quadratic for the *n* = 10 case, they appear constant in the range displayed in panels (a) and (b) of Fig. 2. In panels (c) and (d) of the same figure, we show analogous figures plotted in log-log scale, over a much wider range of batch sizes, to more clearly showcase the scalings.

Empirically, we find that the cost relations derived in Section 2.3 correctly describe the scaling, when the compute cost surpasses the constant kernel launch cost. The `SupCon` loss has quadratic scaling in this regime, while the `NaryMSD` loss is linear when holding *G* constant, and quadratic when holding *n* constant, but in the latter case the prefactor is small compared with that of `SupCon`.

Panels (c) and (d) of Fig. 2 show the results of a least-squares power law regression *t* = *kB*^*p*^, of the mean wall times, obtained by fitting log*t* against log *B*. For our specific PyTorch implementation, on GPU, the prefactor for the `NaryMSD` in the quadratic regime is around 2.75x smaller than that for `SupCon`, in eager mode, and 4x smaller, in compiled mode (only prefactors corresponding to fits with the same order are commensurable). All series were fitted starting from the batch sizes where the compute cost first overcomes the kernel launch overhead.

In all results that follow we focus on the regularizing aspect of the loss, and we do not explore this large batch size regime during training. However, the scaling characteristics of our loss in this regime open the door for coupling it with memory-based contrastive approaches [31, 62]. This is beyond the scope of this article and is left for future work.

### 3.2 Evaluation of the NaryMSD and SupCon losses, and their Tanimoto-weighted variants

Each panel of Fig. 3 shows the distribution of the latent Euclidean distance between molecules separated by a given GED, for models trained with the contrastive component alone (either `SupCon or NaryMSD`) and with both the contrastive and the reconstruction components (`R+SupCon` and `R+NaryMSD`).

**Figure 3.**
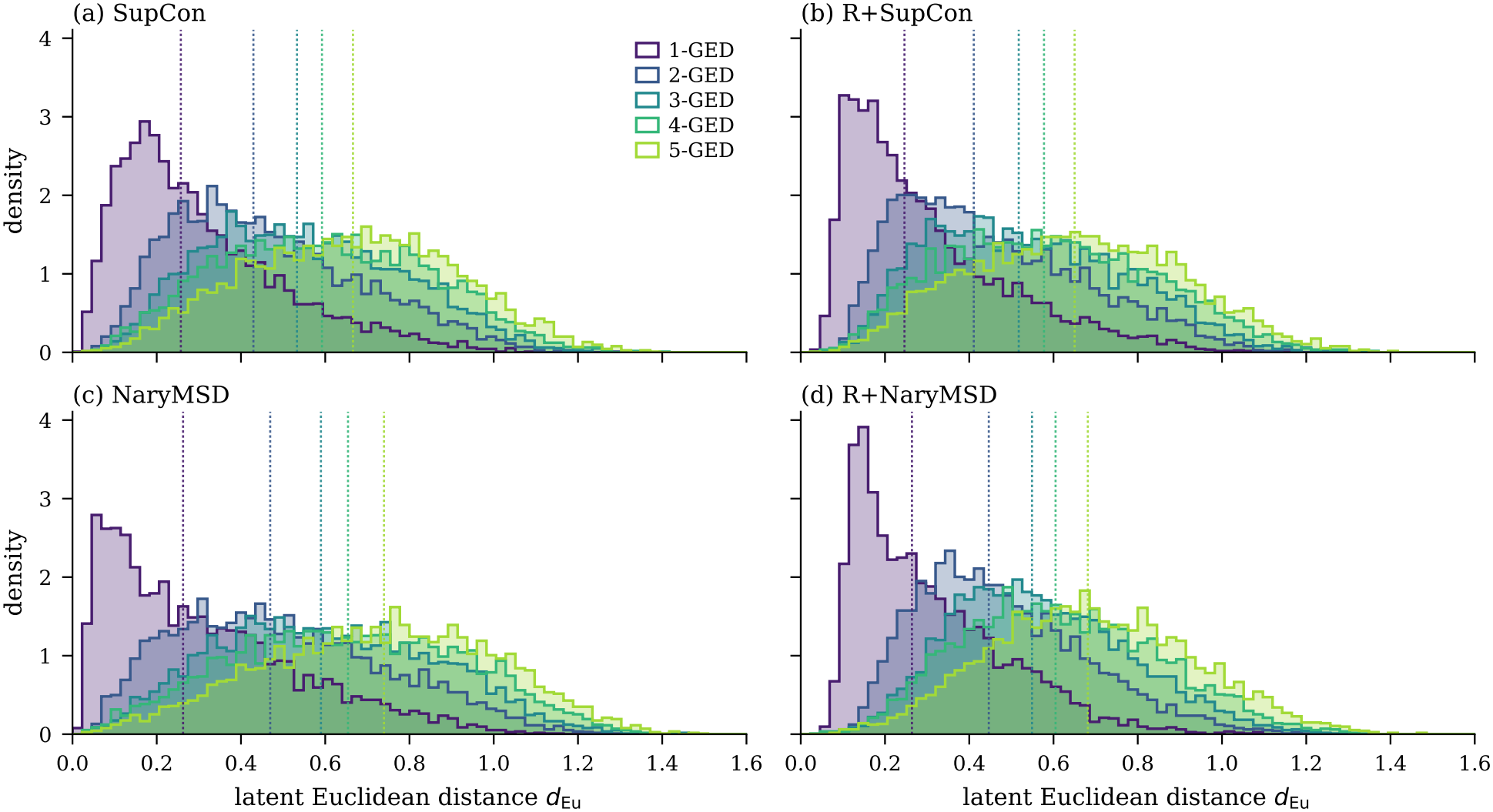
Distributions of Euclidean distances in latent space between anchors and their n-mutants, *n* ∈ {1, …, 5}, for autoencoder models trained with unweighted losses. Panels (a) and (c) correspond to models trained with the contrastive loss only. Panels (b) and (d) correspond to models trained with both the contrastive and the reconstruction terms. Dotted vertical lines mark the median of each distribution. All displayed histograms are reproduced individually in Figs. S4–S7 of the ESI^†^.

Qualitatively, our results reproduce the trends from the SALSA pipeline.[19] For 1-GED, the distributions have a single clear peak located between about 0.06 and 0.17, and display a pronounced right-skewed tail. For increasing GED, the distributions move the right, towards larger Euclidean distances, and become progressively broader and more symmetric. Quantitatively, the median latent distance increases from 0.25–0.26 at 1-GED to 0.65–0.74 at 5-GED (see Table 1 for the exact values). This corresponds to a factor of 2.6–2.8. All four models produce distributions with a very tight peak for 1-GED. The 5-GED the distributions are nearly indistinguishable from each other. Fig. 3 shows therefore that the latent-space ordering is present but noisy.

**Table 1.** Summary metrics that describe the latent space organization over the 5000-anchor evaluation set. *ρ*_total_ is the Spearman correlation between *d*_Eu_ and GED over all 5 × 5000 pairs (anchor, n-mutant); *P*_12_ and *P*_15_ are the probabilities that a randomly drawn 2-GED (resp. 5-GED) pair is farther apart than a randomly drawn 1-GED pair; 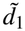 and 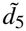 are the median distances of the 1-GED and 5-GED n-mutants; IQR_1_ is the interquartile range of the 1-GED n-mutants; and *ρ*_late_ is the per-anchor Spearman correlation averaged over the last 20% of the training run.

| model | ρ<sub>total</sub> | *P*<sub>12</sub> | *P*<sub>15</sub> | *d̃*<sub>1</sub> | *d̃*<sub>5</sub> | IQR<sub>1</sub> | ρ<sub>late</sub> |
|---|---|---|---|---|---|---|---|
| SupCon | 0.468 | 0.717 | 0.869 | 0.257 | 0.666 | 0.252 | 0.640 |
| R+SupCon | 0.468 | 0.718 | 0.868 | 0.246 | 0.650 | 0.248 | 0.720 |
| NaryMSD | 0.478 | 0.720 | 0.876 | 0.263 | 0.739 | 0.317 | 0.634 |
| R+NaryMSD | 0.524 | 0.754 | 0.902 | 0.264 | 0.682 | 0.248 | 0.721 |
| R+SupCon-TW, *w* = 0.25 | 0.590 | 0.841 | 0.936 | 0.084 | 0.207 | 0.038 | 0.735 |
| R+SupCon-TW, *w* = 0.50 | 0.594 | 0.832 | 0.935 | 0.066 | 0.172 | 0.036 | 0.741 |
| R+SupCon-TW, *w* = 0.75 | 0.559 | 0.825 | 0.928 | 0.055 | 0.150 | 0.034 | 0.725 |
| R+NaryMSD-TW, *w* = 0.25 | 0.602 | 0.846 | 0.939 | 0.111 | 0.323 | 0.063 | 0.755 |
| R+NaryMSD-TW, *w* = 0.50 | 0.577 | 0.828 | 0.933 | 0.079 | 0.232 | 0.051 | 0.756 |

For a more detailed analysis of this ordering, we turn to rank measures, shown also in Table 1. Over all 25 000 pairs (anchor, n-mutant), the Spearman correlation between *d*_Eu_ and GED is 0.468 for both `SupCon` variants, 0.478 for contrastive-only `NaryMSD`, and 0.524 for `R+NaryMSD`. The probability that a randomly drawn 2-GED pair is farther apart than a randomly drawn 1-GED pair is in the range 0.72–0.75, against a value of 0.5, which would correspond to uniformly random draws. For 1-GED against 5-GED pairs, this probability is much higher, approaching 0.90 instead.

As measured by the Euclidean distance, the latent space therefore separates small from large GED very reliably. Adjacent GED mutants are less distinguishable under this metric. Additionally, a model can rank the n-mutants of each anchor correctly while placing the n-mutants of different anchors out of order with respect to the metric.

Fig. 4 shows the corresponding distributions for the Tanimoto-weighted models, `R+SupCon-TW and R+NaryMSD-TW`. The models maintain the shift to larger Euclidean distances for higher GED values, but in this case they produce representations with distances concentrated in a much smaller range. The distributions have narrower peaks and less weight on the tails. The median 1-GED distance decreases from 0.26 to much smaller values, from 0.111 (`R+NaryMSD-TW`, *w* = 0.25) to 0.084 (`R+SupCon-TW`, *w* = 0.25). The interquartile range of the 1-GED n-mutants also decreases from ∼ 0.25 to 0.034–0.063 across all models, a factor of 3.9–7.3. Increasing the weight to 0.5 concentrates the distributions even more. This supports the conclusion that neighbors are more closely packed together in latent space when organized through these losses. To also determine whether the resulting latent space ordering is better when using these Tanimoto weighted variants, we use the same rank statistics based analysis as with the unweighted counterparts.

**Figure 4.**
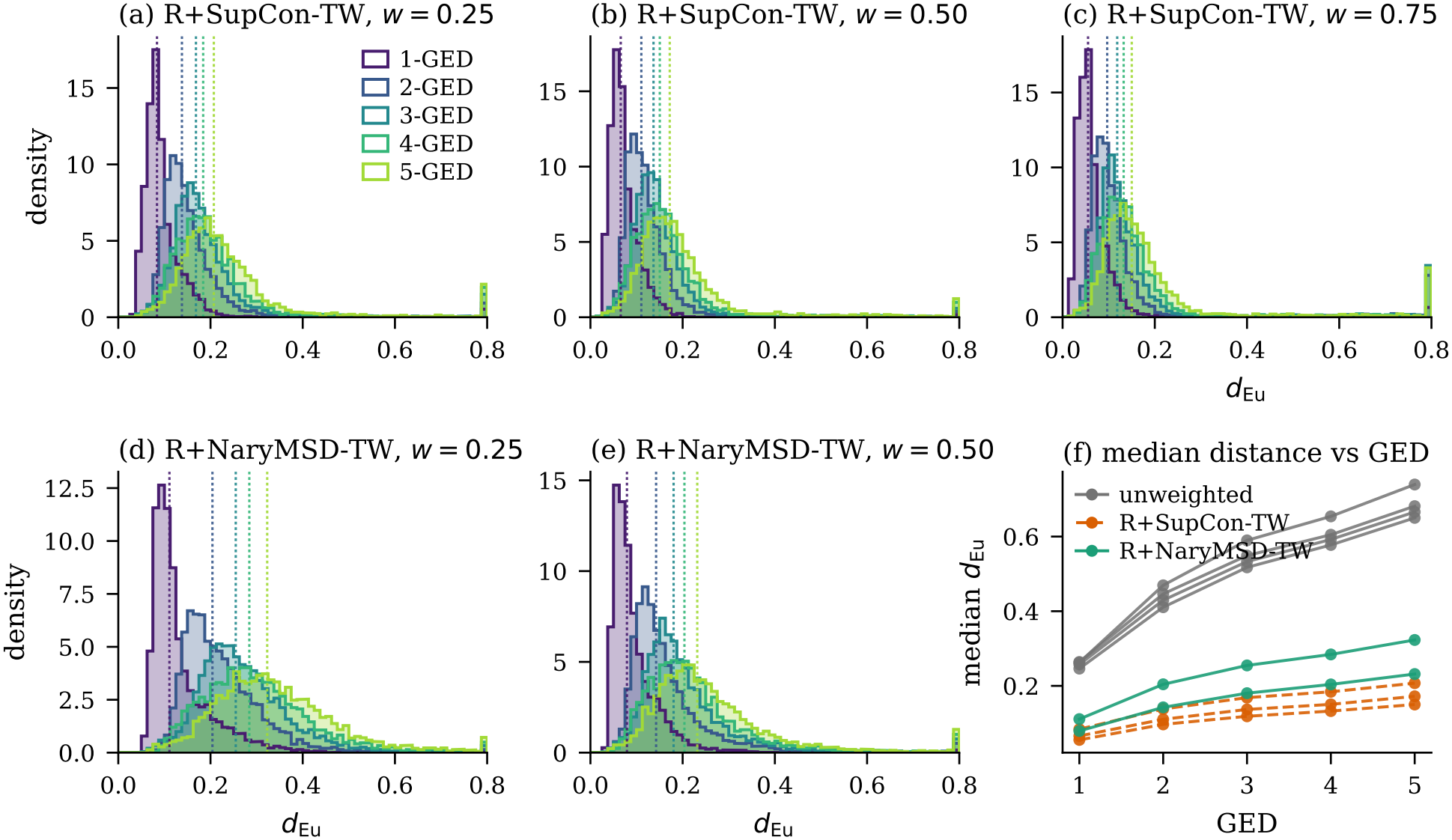
Distributions of Euclidean distances in latent space for autoencoder models trained with a combination of Tanimoto-weighted contrastive and reconstruction losses. Panels (a), (b), and (c) correspond to the `R+SupCon-TW` loss at weights *w* = 0.25, 0.50, and 0.75, and panels (d) and (e) to the `R+NaryMSD-TW` loss at *w* = 0.25 and 0.50. The horizontal range is about half that of Fig. 3. The final bin of each panel contains all molecules with *d*_Eu_ ≥ 0.8. Depending on the model, this is between 0.14% and 4.2%. Panel (f) shows the median distance at each GED for all models in Table 1. The histograms in panels (a)–(e) are reproduced individually in Figs. S8–S12 of the ESI^†^.

Table 1 confirms that this is indeed the case: Tanimoto weighting the losses improves ordering. For `R+NaryMSD`, the GED-dependance on the shift increases after Tanimoto weighting, with the ratio 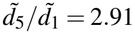 for `R+NaryMSD-TW` (*w* = 0.25) being 13% higher than that of the corresponding unweighted model. Furthermore, every discrimination statistic improves. The total correlation increases from 0.524 to 0.602, and the probability of correctly ordering a 1-GED against a 2-GED randomly drawn pair also increases from 0.754 to 0.846. However, the effect is not maintained when increasing the weight further. At *w* = 0.75 the `R+SupCon-TW` models produce pronounced peaks at low Euclidean distances, even for the higher-GED pairs, and both *ρ*_total_ and *P*_12_ fall back to 0.559 and 0.825 respectively. We hypothesize that an excess Tanimoto weight saturates the contrastive signal, making it too hard for the model to learn any graph similarity besides the explicit Tanimoto weight. Increasing the Tanimoto weights further results in unstable training curves with spurious high training loss peaks (not shown). We attribute this to the large exponents stemming from the increased Tanimoto weights.

Finally, we plot the Spearman correlation throughout training trajectories to better analyze the contribution of the different loss terms to the ranking as a run progresses. The trajectories in Fig. 5a demonstrate the contribution of the reconstruction loss to the latent structure. Although the contrastive-only `SupCon` and `NaryMSD` models maintain positive correlations, their Spearman coefficients fluctuate around 0.64, and decrease slightly as training progresses. In contrast, models trained with both the contrastive and the reconstruction losses improve steadily and converge to 0.72. The reconstruction term contributes about 0.08 to *ρ*. While `NaryMSD` exhibits an earlier increase in correlation, the two joint models attain very similar final values. Reconstruction thus improves the ordering of latent distances with respect to GED.

**Figure 5.**
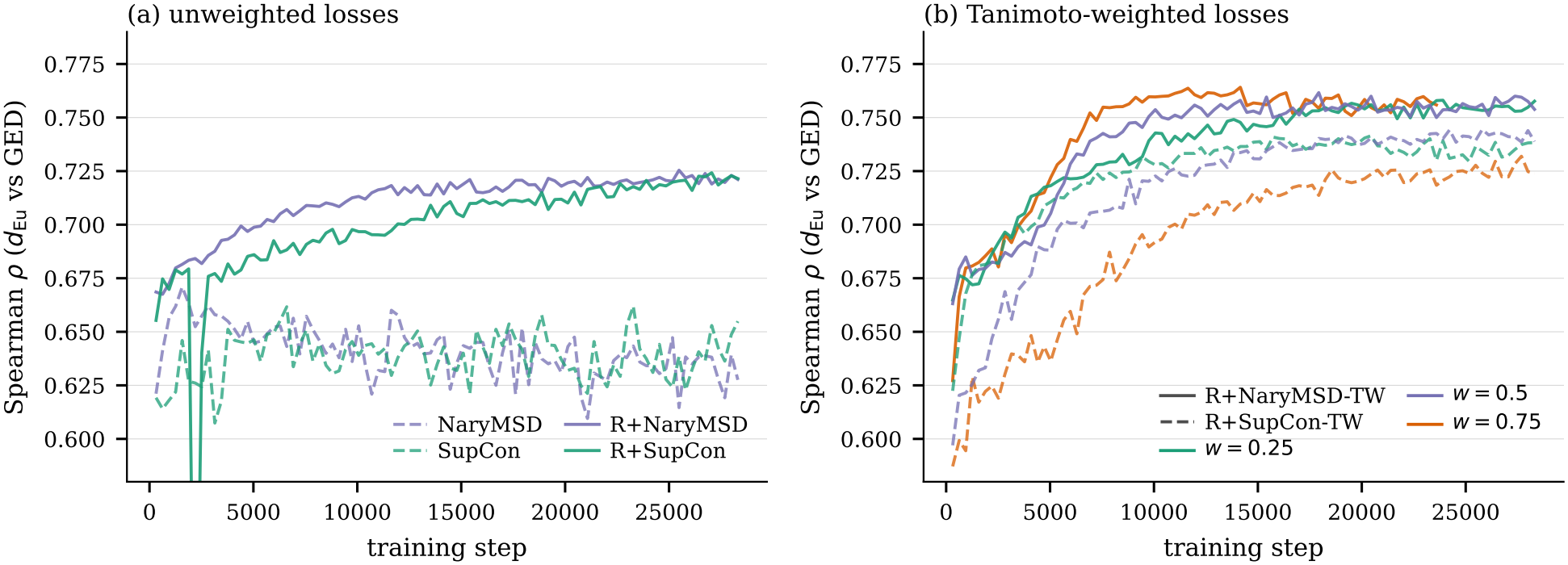
Progression of the per-anchor Spearman rank correlation between latent-space Euclidean distances and GED during training, for models supervised with 1-GED mutation labels. Dashed traces correspond to models trained with the contrastive term only (`Contra`), and continuous traces to models trained with both the contrastive and the reconstruction terms (`R+Contra`). Panel (a) shows the unweighted losses, and panel (b) the Tanimoto-weighted losses at three values of the weight *w*. The vertical axis is clipped at *ρ* = 0.58, since the `R+SupCon` trace in panel (a) decreases transiently to *ρ* = 0.43 near step 2000.

As shown in Fig. 5b, Tanimoto weighting further improves the ordering. The `R+NaryMSD-TW` models achieve correlations ranging from 0.755 to 0.758, compared with 0.721 for the corresponding unweighted models (a 5% improvement), while `R+SupCon-TW` reaches 0.735 and 0.741 at weights of 0.25 and 0.5, and only 0.725 at 0.75. Despite differences in their early trajectories, the variants with different weights converge to similar values in the late training stage. This suggests that, for rank correlation statistics, the weight mainly affects the fitting dynamics. The weight with the highest value in Table 1 differs between statistics and models, but with respect to both *ρ*_late_ and *ρ*_total_ the differences can’t be distinguished from noise.

### 3.3 BitBIRCH Cluster Weak Supervision: Learning implicit structure using BitBIRCH cluster labels

To obtain a more efficient dataset labeling procedure, we introduce the BitBIRCH Cluster Weak Supervision (BBCWS) labeling scheme, which assigns all molecules in the same fingerprint cluster of a dataset to the same class. Clustering methods are routinely used in contrastive learning schemes, for instance in computer vision,[63, 64] but they have not been widely adopted for molecular representations. This is likely due to their computational cost: the Taylor–Butina [65, 66] algorithm, the default choice, requires the full *O*(*N*^2^) similarity matrix over the full library to be clustered. This is an even higher cost than `SupCon’s` quadratic scaling with the batch size. Since BitBIRCH [37, 55, 56] scales linearly with the number of molecules, we use it to label very large datasets efficiently. This method could conceivably be used for labeling and training on industry-scale datasets, such as ZINC subsets. We do not explore this direction in the current work, and cluster the augmented curated dataset instead, in order to keep our approach consistent and comparable with the labeling process based on mutations, used elsewhere in this work.

For the BBCWS procedure, we generate the ECFP4 fingerprints of the curated, augmented dataset and cluster them with BitBIRCH using the diameter merge criterion, which guarantees that the average pairwise Tanimoto similarity inside every cluster is above the chosen threshold. We assign all members of each cluster to the same class. Batches are assembled by drawing groups of equally labeled molecules, in the same way as for the mutation-based supervision. The labeling cost for a library of *N* molecules is the cost of a single BitBIRCH pass over it. For reference, this takes less than 10 minutes in modern workstation.[37] For this work, we employ a similarity threshold of 0.3 and a branching factor of 254.[55]

The classes produced by BBCWS are less homogeneous than those built from 1-GED mutations. A fingerprint cluster is defined by the average Tanimoto similarity of its members, so two molecules can share a label while being several graph edits apart. This may be a more chemically relevant notion of graph similarity than 1-GED, since fingerprints are widely used as molecular descriptors in cheminformatics.[10, 12] BitBIRCH batches therefore contain fewer trivially similar molecules, which makes the contrastive task harder and the signal stronger, at the cost of noisier labels.

Replacing mutation labels with BitBIRCH cluster assignments changes the training dynamics substantially (Fig. 6a). Among the unweighted models, `R+NaryMSD` reaches a late-training correlation of 0.721 and stays at this value for the rest of the run. This is the same value as under 1-GED supervision (Table 1), so the cluster labels are as effective as ten explicitly generated and filtered mutants per anchor. In stark contrast, the `R+SupCon` correlation reaches a maximum of *ρ* = 0.733 and then decreases steadily to 0.658. This final value is below its contrastive-only ablation (0.678).

**Figure 6.**
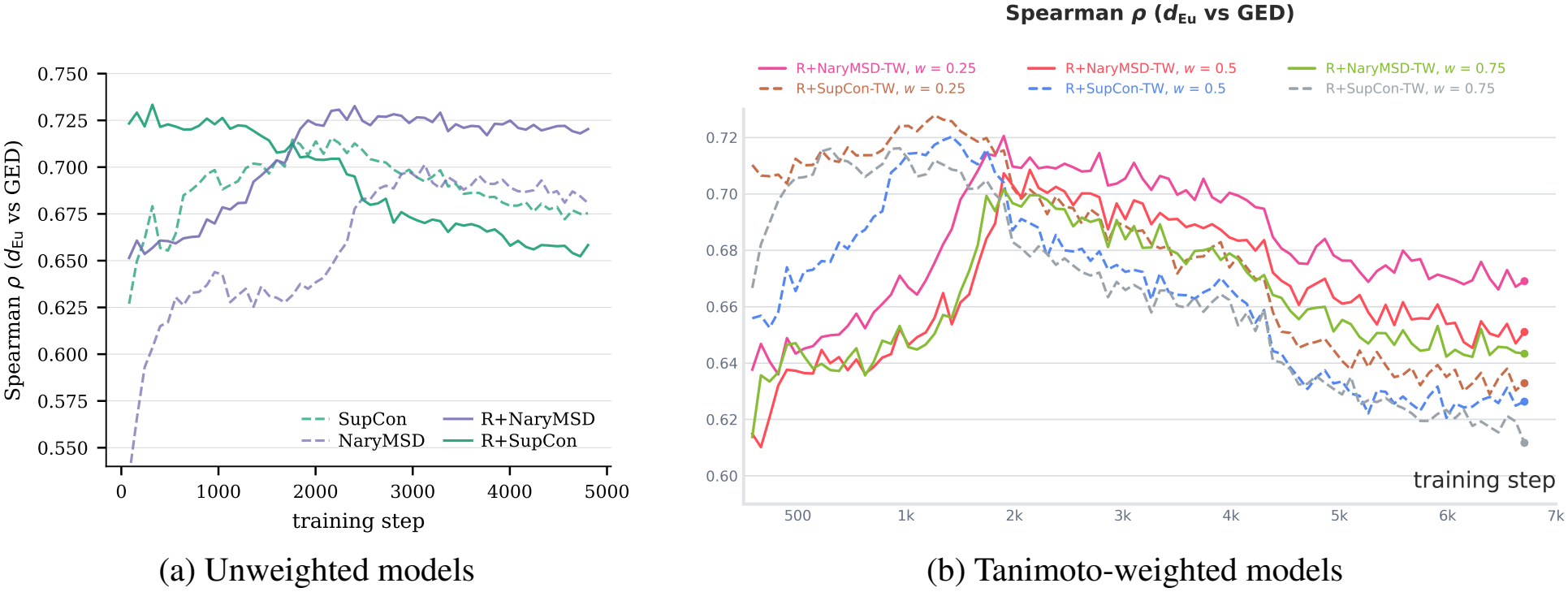
Progression of the per-anchor Spearman rank correlation between latent-space Euclidean distances and GEDs over the course of training for autoencoder models trained on a dataset labeled using the BitBIRCH Cluster Weak Supervision (BBCWS) procedure. Dashed traces represent models trained with the contrastive term only, continuous traces models trained with both the contrastive and the reconstruction terms. Panel (a) presents the results for the unweighted models, panel (b) the corresponding results for the Tanimoto-weighted losses.

A likely origin of this asymmetry is eq. (6). BBCWS labels are noisier than 1-GED labels by construction, since a fingerprint cluster only constrains the average similarity. In the `NaryMSD` loss, a mislabeled molecule enters only through the group mean: replacing one unit vector by another changes 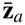 by at most ∼ 1*/n*_*a*_. In `SupCon`, the same molecule appears as a hard positive in each of the *n*_*a*_ − 1 log terms of the other members of its group, with a total weight that is independent of the group size. This means that training with `NaryMSD` has the effect of attenuating the label noise, which is a desirable property for weak supervision. We argue that most natural labeling methods applied to real, chemically relevant datasets produce labels with this kind of noise.

The Tanimoto-weighted models show a non-monotonic behavior under BBCWS supervision, with an early improvement followed by a decrease of the GED correlation (Fig. 6b). The maximum correlation is between *ρ* ≈ 0.70 and 0.73 across all six variants, and the correlation then decreases. The maxima of the `R+SupCon-TW` variants occur earlier than those of the `R+NaryMSD-TW` variants, likely due to the same noise robustness of `NaryMSD`. Consistent with the unweighted results, within these variants `NaryMSD` gives the better ordering, and `R+NaryMSD-TW` at *w* = 0.25 has the highest late-training correlation of this group. Unlike the 1-GED case of Fig. 5b, in these experiments Tanimoto weighting gives no sustained improvement under BitBIRCH supervision.

Under BBCWS, the labels and the weights are no longer partially independent sources of information: both come from Tanimoto similarity comparisons. Weighting the loss by the similarity may amplify the bias introduced by the clustering, and with enough steps the models overfit. This is consistent with the slow decay observed. Under the mutation supervision, the two sources are mostly independent. This suggests omitting Tanimoto weights for `NaryMSD` when using BBCWS is a better approach.

Alternatively, to keep the advantages of the Tanimoto weighted versions of the losses under BBCWS, balancing the weights to achieve later convergence of the contrastive task may be beneficial. However, we do not explore this last approach in this work.

### 3.4 Behavior of the model for out-of-distribution holdout sets

The curation step described in Section 2.1 removes every molecule with more than 35 heavy atoms from the training data. To assess the behavior of the learned representations on the long tail of large molecules that is absent from training, we evaluate models trained with BBCWS on two sets: an in-distribution set, and a set that also contains molecules with more than 35 heavy atoms, which is out-of-distribution (Fig. 7).

**Figure 7.**
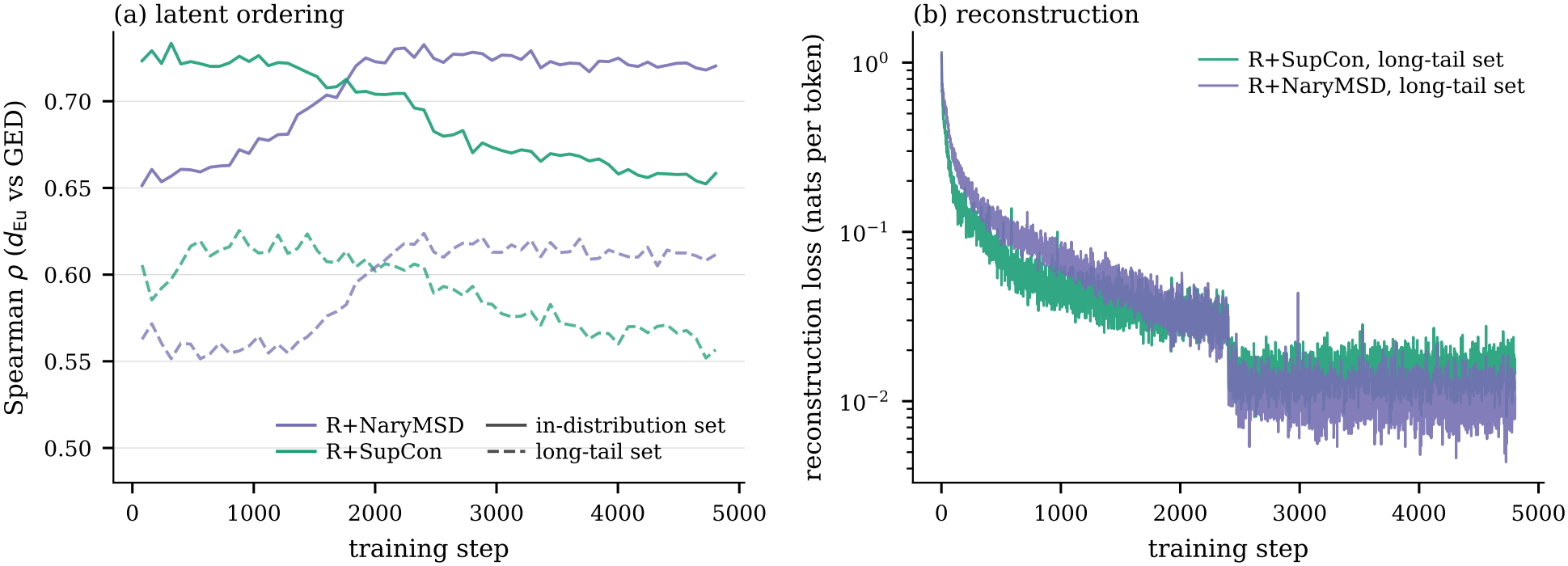
Effect of the long tail of large molecules on the learned representations, for BBCWS-supervised models trained with both the contrastive and the reconstruction terms, on a training set without molecules of more than 35 heavy atoms. Panel (a) compares the progression of the latent distance–GED Spearman rank correlation evaluated on a set that includes (dashed) and on a set that excludes (continuous) SMILES strings of more than 35 heavy atoms. Panel (b) shows the corresponding reconstruction loss on the set with the long tail, on a logarithmic scale.

For the OOD set, the correlation decreases by a similar amount for both `NaryMSD` and `SupCon`. On the set with the long tail, the late-training correlation of the `R+NaryMSD` model falls by 15%, and that of the `R+SupCon` model by 14%. Measured from the respective maxima, the two decreases are around 0.1.

Panel (b) shows the reconstruction loss on the set with the long tail. It falls from ≈ 1.1 (in loss-per-token units) at initialization to around 0.01 at the end of training. The models thus reconstruct large molecules that were absent from training almost perfectly, but the quality of the latent ordering degrades somewhat.

From this long-tail analysis infer a limitation of the current models. Models trained on libraries without large molecules lose correlation when evaluated on an OOD holdout set, while they reconstruct those molecules almost perfectly. A well-fitted decoder does not necessarily guarantee the same degree of latent space organization outside the training set, but reconstruction is nevertheless maintained.

## 4 Conclusions

We introduced the N-ary MSD loss (`NaryMSD`), a GPU-capable contrastive loss for learning latent representations of chemical space. For a fixed number of groups *G*, its cost is linear in the batch size *B*. For a fixed group size *n*, its quadratic pairwise term is reduced by a factor of *n*^2^ with respect to `SupCon`. Our timing benchmarks follow these scalings once the compute cost exceeds the kernel launch overhead. In the quadratic regime, the prefactor of `NaryMSD` is 2.75 times smaller than that of `SupCon` in eager mode, and 4 times smaller after `torch.compile. NaryMSD` is significantly faster, and more memory and compute efficient than `SupCon` in the large-batch regime. This is useful for contrastive methods that require large batches.

Coupled with this loss, we introduced a Tanimoto-weighted loss term, which explicitly biases the latent representations towards encoding local graph-level features. Under 1-GED supervision, the `R+NaryMSD-TW` models increase the per-anchor distance–GED correlation by 5% and the probability of correctly ordering adjacent GED pairs by up to 12% with respect to `R+NaryMSD`. The same approach could be extended to molecular properties or synthetic accessibility scores.

We also showed that cluster supervision can replace the costly generation and labeling of molecules according to their GED. BitBIRCH labeling scales linearly with the number of molecules, and can be applied to datasets of hundreds of millions to billions of molecules.[37] With `NaryMSD`, BBCWS labels give the same correlation as ten explicit mutants per anchor (*ρ* = 0.721 in both cases). BBCWS labels contain a certain degree of noise, which discourages overfitting. A group-level contrastive loss such as `NaryMSD` is suited to such labels, since it attenuates the influence of mislabeled molecules. We argue that most natural labeling methods on chemically relevant datasets are bound to have this feature.

Several directions are left for future work. We plan to explore combining the large-batch regime of `NaryMSD` with memory-based contrastive approaches,[31, 62] and BBCWS labeling and training could be scaled to industry-scale libraries, such as ZINC subsets. Under BBCWS, descriptors orthogonal to ECFP4 fingerprints could introduce other types of organization in the latent space. Finally, the learned representations could serve as a basis for property predictors, and for interpolation and optimization in latent space.

All our methods are implemented in the open-source package NaryCL, which can be used to reproduce all the experiments in this article. We expect this to encourage further work on these approaches to representation learning in chemical space. The linear cost of `NaryMSD` also makes contrastive training feasible at batch sizes that were previously too costly.

## 5 Author contributions

IP: Conceptualization, Methodology, Software, Validation, Formal Analysis, Investigation, Data Curation, Writing, Visualization.

AS: Conceptualization, Methodology, Software, Validation, Formal Analysis, Investigation, Data Curation, Writing, Visualization.

SP: Software, Validation, Formal Analysis.

MNAP: Software, Validation, Formal Analysis.

RAMQ: Conceptualization, Methodology, Formal Analysis, Investigation, Writing, Supervision, Funding Acquisition.

## 7 Data availability

The NaryCL package, which implements all losses proposed in this article, is open-source software released under the GPL-3.0 license. Code and installation instructions can be found at the GitHub repository https://github.com/mqcomplab/narycl. The scripts that regenerate every figure and every number quoted in this article from the logged run data are included in the `scripts/` directory of the manuscript repository.

## 8 Acknowledgements

IP, AS, and RAMQ thank and acknowledge funding from the National Institute of General Medical Sciences of the National Institutes of Health, under award R35GM150620. IP further acknowledges support from the BIDMaP Fellowship program. All authors acknowledge technical support from the HiPerGator cluster at the University of Florida.

## References

[1] Christopher Lipinski and Andrew Hopkins. Navigating chemical space for biology and medicine. Nature, 432 (7019):855–861, 2004. doi: 10.1038/nature03193.

[2] Connor W. Coley. Defining and exploring chemical spaces. Trends in Chemistry, 3(2):133–145, 2021. doi: 10.1016/j.trechm.2020.11.004.

[3] Jean-Louis Reymond. Chemical space as a unifying theme for chemistry. Journal of Cheminformatics, 17(1):6, 2025. doi: 10.1186/s13321-024-00940-y.

[4] David Weininger. SMILES, a chemical language and information system. 1. Introduction to methodology and encoding rules. Journal of Chemical Information and Computer Sciences, 28(1):31–36, 1988. doi: 10.1021/ci00057a005.

[5] Joseph L. Durant, Burton A. Leland, Douglas R. Henry, and James G. Nourse. Reoptimization of MDL keys for use in drug discovery. Journal of Chemical Information and Computer Sciences, 42(6):1273–1280, 2002. doi: 10.1021/ci010132r.

[6] David Rogers and Mathew Hahn. Extended-Connectivity Fingerprints. Journal of Chemical Information and Modeling, 50(5):742–754, May 2010. ISSN 1549-9596. doi: 10.1021/ci100050t.

[7] Alice Capecchi, Daniel Probst, and Jean-Louis Reymond. One molecular fingerprint to rule them all: drugs, biomolecules, and the metabolome. Journal of Cheminformatics, 12(1):43, 2020. doi: 10.1186/s13321-020-00445-4.

[8] Paul Jaccard. The Distribution of the Flora in the Alpine Zone. New Phytologist, 11(2):37–50, 1912. ISSN 1469-8137. doi: 10.1111/j.1469-8137.1912.tb05611.x.

[9] T. T. Tanimoto. An elementary mathematical theory of classification and prediction. IBM Internal Report, 1957.

[10] Dávid Bajusz, Anita Rácz, and Károly Héberger. Why is Tanimoto index an appropriate choice for fingerprint-based similarity calculations? Journal of Cheminformatics, 7(1):20, 2015. doi: 10.1186/s13321-015-0069-3.

[11] Adrià Cereto-Massagué, María José Ojeda, Cristina Valls, Miquel Mulero, Santiago Garcia-Vallvé, and Gerard Pujadas. Molecular fingerprint similarity search in virtual screening. Methods, 71:58–63, 2015. doi: 10.1016/j.ymeth.2014.08.005.

[12] Kenneth López-Pérez, Juan F. Avellaneda-Tamayo, Lexin Chen, Edgar López-López, K. Eurídice Juárez-Mercado, José L. Medina-Franco, and Ramón Alain Miranda-Quintana. Molecular similarity: Theory, applications, and perspectives. Artificial Intelligence Chemistry, 2:100077, 2024. doi: 10.1016/j.aichem.2024.100077.

[13] Gerald Maggiora, Martin Vogt, Dagmar Stumpfe, and Jürgen Bajorath. Molecular similarity in medicinal chemistry. Journal of Medicinal Chemistry, 57(8):3186–3204, 2014. doi: 10.1021/jm401411z.

[14] Kenneth Lopez Perez, Edgar López-López, Flavie Soulage, Eloy Felix, José L. Medina-Franco, and Ramón Alain Miranda-Quintana. Growth vs diversity: A time-evolution analysis of the chemical space. Journal of Chemical Information and Modeling, 65(13):6788–6796, 2025. doi: 10.1021/acs.jcim.5c00347.

[15] Derek van Tilborg, Alisa Alenicheva, and Francesca Grisoni. Exposing the limitations of molecular machine learning with activity cliffs. Journal of Chemical Information and Modeling, 62(23):5938–5951, 2022. doi: 10.1021/acs.jcim.2c01073.

[16] Dagmar Stumpfe and Jürgen Bajorath. Exploring activity cliffs in medicinal chemistry. Journal of Medicinal Chemistry, 55(7):2932–2942, 2012. doi: 10.1021/jm201706b.

[17] Timothy B. Dunn, Edgar López-López, Taewon D. Kim, José L. Medina-Franco, and Ramón Alain Miranda-Quintana. Exploring activity landscapes with extended similarity: Is Tanimoto enough? Molecular Informatics, 42(7):2300056, 2023. doi: 10.1002/minf.202300056.

[18] Kenneth López-Pérez and Ramón Alain Miranda-Quintana. iCliff Taylor’s version: Robust and efficient activity cliff determination. Journal of Chemical Information and Modeling, 65(11):5801–5810, 2025. doi: 10.1021/acs.jcim.5c00506.

[19] Kathryn E Kirchoff, Travis Maxfield, Alexander Tropsha, and Shawn M Gomez. Salsa: Semantically-aware latent space autoencoder. In Proceedings of the AAAI Conference on Artificial Intelligence, volume 38, pages 13211–13219, 2024.

[20] Rafael Gómez-Bombarelli, Jennifer N. Wei, David Duvenaud, José Miguel Hernández-Lobato, Benjamín Sánchez-Lengeling, Dennis Sheberla, Jorge Aguilera-Iparraguirre, Timothy D. Hirzel, Ryan P. Adams, and Alán Aspuru-Guzik. Automatic chemical design using a data-driven continuous representation of molecules. ACS Central Science, 4(2):268–276, 2018. doi: 10.1021/acscentsci.7b00572.

[21] Sabrina Jaeger, Simone Fulle, and Samo Turk. Mol2vec: Unsupervised machine learning approach with chemical intuition. Journal of Chemical Information and Modeling, 58(1):27–35, 2018. doi: 10.1021/acs.jcim.7b00616.

[22] Krisztina Zsigmond, Akash Surendran, Lexin Chen, and Ramón Alain Miranda-Quintana. The Shape of Chemical Space, September 2025. URL https://www.biorxiv.org/content/10.1101/2025.09.23.678151v1. ISSN: 2692-8205 Pages: 2025.09.23.678151 Section: New Results.

[23] Akash Surendran, Krisztina Zsigmond, Kenneth López-Pérez, and Ramón Alain Miranda-Quintana. Is the Tanimoto similarity a metric? Journal of Mathematical Chemistry, 63(5):1229–1240, 2025. doi: 10.1007/s10910-025-01721-0.

[24] Zaccary Alperstein, Artem Cherkasov, and Jason Tyler Rolfe. All SMILES variational autoencoder, 2019. arXiv:1905.13343.

[25] Wengong Jin, Regina Barzilay, and Tommi Jaakkola. Junction tree variational autoencoder for molecular graph generation. In Proceedings of the 35th International Conference on Machine Learning, volume 80 of PMLR, pages 2323–2332, 2018.

[26] Ilya Sutskever, Oriol Vinyals, and Quoc V. Le. Sequence to sequence learning with neural networks. In Advances in Neural Information Processing Systems, volume 27, 2014.

[27] Diederik P. Kingma and Max Welling. Auto-encoding variational Bayes, 2014. International Conference on Learning Representations; arXiv:1312.6114.

[28] Seyone Chithrananda, Gabriel Grand, and Bharath Ramsundar. ChemBERTa: Large-scale self-supervised pre-training for molecular property prediction, 2020. arXiv:2010.09885.

[29] Jerret Ross, Brian Belgodere, Vijil Chenthamarakshan, Inkit Padhi, Youssef Mroueh, and Payel Das. Large-scale chemical language representations capture molecular structure and properties. Nature Machine Intelligence, 4 (12):1256–1264, 2022. doi: 10.1038/s42256-022-00580-7.

[30] Ting Chen, Simon Kornblith, Mohammad Norouzi, and Geoffrey Hinton. A simple framework for contrastive learning of visual representations. In Proceedings of the 37th International Conference on Machine Learning, volume 119 of PMLR, pages 1597–1607, 2020.

[31] Kaiming He, Haoqi Fan, Yuxin Wu, Saining Xie, and Ross Girshick. Momentum contrast for unsupervised visual representation learning. In Proceedings of the IEEE/CVF Conference on Computer Vision and Pattern Recognition (CVPR), pages 9729–9738, 2020.

[32] Prannay Khosla, Piotr Teterwak, Chen Wang, Aaron Sarna, Yonglong Tian, Phillip Isola, Aaron Maschinot, Ce Liu, and Dilip Krishnan. Supervised contrastive learning. In Advances in Neural Information Processing Systems, volume 33, pages 18661–18673, 2020.

[33] Yuyang Wang, Jianren Wang, Zhonglin Cao, and Amir Barati Farimani. Molecular contrastive learning of representations via graph neural networks. Nature Machine Intelligence, 4(3):279–287, 2022. doi: 10.1038/s42256-022-00447-x.

[34] Florian Schroff, Dmitry Kalenichenko, and James Philbin. FaceNet: A unified embedding for face recognition and clustering. In Proceedings of the IEEE Conference on Computer Vision and Pattern Recognition (CVPR), pages 815–823, 2015.

[35] Kihyuk Sohn. Improved deep metric learning with multi-class N-pair loss objective. In Advances in Neural Information Processing Systems, volume 29, 2016.

[36] Yuning You, Tianlong Chen, Yongduo Sui, Ting Chen, Zhangyang Wang, and Yang Shen. Graph contrastive learning with augmentations. In Advances in Neural Information Processing Systems, volume 33, pages 5812–5823, 2020.

[37] Ignacio Pickering, Krisztina Zsigmond, Kenneth López Pérez, Miroslav Lžičař, and Ramón Alain Miranda-Quintana. Bitbirch-lean: chemical space in the palm of your workstation. bioRxiv, 2025.

[38] Ramón Alain Miranda-Quintana, Dávid Bajusz, Anita Rácz, and Károly Héberger. Extended similarity indices: The benefits of comparing more than two objects simultaneously. Part 1: Theory and characteristics†. Journal of Cheminformatics, 13(1):32, April 2021. ISSN 1758-2946. doi: 10.1186/s13321-021-00505-3.

[39] Ramón Alain Miranda-Quintana, Anita Rácz, Dávid Bajusz, and Károly Héberger. Extended similarity indices: The benefits of comparing more than two objects simultaneously. Part 2: Speed, consistency, diversity selection. Journal of Cheminformatics, 13(1):33, April 2021. ISSN 1758-2946. doi: 10.1186/s13321-021-00504-4.

[40] Kenneth López-Pérez, Taewon D. Kim, and Ramón Alain Miranda-Quintana. iSIM: Instant similarity. Digital Discovery, 3(6):1160–1171, June 2024. ISSN 2635-098X. doi: 10.1039/D4DD00041B.

[41] Kenneth Lopez-Perez, Bill Zhao, and Ramón Alain Miranda-Quintana. iSIM-Sigma: Efficient standard deviation calculation for molecular similarity. Journal of Chemical Information and Modeling, 65(13):6797–6808, 2025. doi: 10.1021/acs.jcim.5c00894.

[42] Barbara Zdrazil, Eloy Felix, Fiona Hunter, Emma J Manners, James Blackshaw, Sybilla Corbett, Marleen de Veij, Harris Ioannidis, David Mendez Lopez, Juan F Mosquera, Maria Paula Magarinos, Nicolas Bosc, Ricardo Arcila, Tevfik Kizilören, Anna Gaulton, A Patrícia Bento, Melissa F Adasme, Peter Monecke, Gregory A Landrum, and Andrew R Leach. The ChEMBL Database in 2023: A drug discovery platform spanning multiple bioactivity data types and time periods. Nucleic Acids Research, 52(D1):D1180–D1192, January 2024. ISSN 0305-1048. doi: 10.1093/nar/gkad1004.

[43] Greg Landrum. RDKit: Open-source cheminformatics, 2006–2025.

[44] Mariya Popova, Olexandr Isayev, and Alexander Tropsha. Deep reinforcement learning for de novo drug design. Science Advances, 4(7):eaap7885, July 2018. doi: 10.1126/sciadv.aap7885. URL https://www.science.org/doi/full/10.1126/sciadv.aap7885.

[45] Ashish Vaswani, Noam Shazeer, Niki Parmar, Jakob Uszkoreit, Llion Jones, Aidan N. Gomez, Łukasz Kaiser, and Illia Polosukhin. Attention is all you need. In Advances in Neural Information Processing Systems, volume 30, 2017.

[46] Ruibin Xiong, Yunchang Yang, Di He, Kai Zheng, Shuxin Zheng, Chen Xing, Huishuai Zhang, Yanyan Lan, Liwei Wang, and Tie-Yan Liu. On layer normalization in the transformer architecture. In Proceedings of the 37th International Conference on Machine Learning, volume 119 of PMLR, pages 10524–10533, 2020.

[47] Nitish Srivastava, Geoffrey Hinton, Alex Krizhevsky, Ilya Sutskever, and Ruslan Salakhutdinov. Dropout: a simple way to prevent neural networks from overfitting. Journal of Machine Learning Research, 15(1):1929–1958, 2014.

[48] Dan Hendrycks and Kevin Gimpel. Gaussian error linear units (GELUs), 2016.

[49] Vinod Nair and Geoffrey E. Hinton. Rectified linear units improve restricted Boltzmann machines. In Proceedings of the 27th International Conference on Machine Learning (ICML), pages 807–814, 2010.

[50] Alec Radford, Jeffrey Wu, Rewon Child, David Luan, Dario Amodei, and Ilya Sutskever. Language models are unsupervised multitask learners, 2019. OpenAI technical report.

[51] Diederik P. Kingma and Jimmy Ba. Adam: A method for stochastic optimization. In 3rd International Conference on Learning Representations, 2015. URL https://arxiv.org/abs/1412.6980.

[52] Ilya Loshchilov and Frank Hutter. Decoupled weight decay regularization. In International Conference on Learning Representations, 2018. URL https://openreview.net/forum?id=Bkg6RiCqY7.

[53] Dhiraj Kalamkar, Dheevatsa Mudigere, Naveen Mellempudi, Dipankar Das, Kunal Banerjee, Sasikanth Avancha, Dharma Teja Vooturi, Nataraj Jammalamadaka, Jianyu Huang, Hector Yuen, Jiyan Yang, Jongsoo Park, Alexander Heinecke, Evangelos Georganas, Sudarshan Srinivasan, Abhisek Kundu, Misha Smelyanskiy, Bharat Kaul, and Pradeep Dubey. A study of BFLOAT16 for deep learning training, 2019.

[54] Aaron van den Oord, Yazhe Li, and Oriol Vinyals. Representation learning with contrastive predictive coding, 2018. 1807.03748.

[55] Kenneth López Pérez, Vicky Jung, Lexin Chen, Kate Huddleston, and Ramón Alain Miranda-Quintana. Bit-BIRCH: efficient clustering of large molecular libraries. Digital Discovery, 4(4):1042–1051, April 2025. ISSN 2635-098X. doi: 10.1039/D5DD00030K. URL https://pubs.rsc.org/en/content/articlelanding/2025/dd/d5dd00030k. Publisher: RSC.

[56] Kenneth López Pérez, Kate Huddleston, Vicky Jung, and Ramón Alain Miranda-Quintana. BitBIRCH Clustering Refinement Strategies. Journal of Chemical Information and Modeling, 65(11):5280–5288, June 2025. ISSN 1549-9596. doi: 10.1021/acs.jcim.5c00627. URL https://doi.org/10.1021/acs.jcim.5c00627. Publisher: American Chemical Society.

[57] Adam Paszke, Sam Gross, Francisco Massa, Adam Lerer, James Bradbury, Gregory Chanan, Trevor Killeen, Zeming Lin, Natalia Gimelshein, Luca Antiga, et al. Pytorch: An imperative style, high-performance deep learning library. Advances in neural information processing systems, 32, 2019.

[58] NVIDIA Corporation. CUDA programming guide, section 4.2: CUDA graphs, 2026. URL https://docs.nvidia.com/cuda/cuda-programming-guide/04-special-topics/cuda-graphs.html. CUDA 13.5 documentation, last updated October 31, 2026.

[59] Jason Ansel, Edward Yang, Horace He, Natalia Gimelshein, Animesh Jain, Michael Voznesensky, et al. Py-Torch 2: Faster machine learning through dynamic Python bytecode transformation and graph compilation. In Proceedings of the 29th ACM International Conference on Architectural Support for Programming Languages and Operating Systems (ASPLOS), pages 929–947, 2024. doi: 10.1145/3620665.3640366.

[60] Horst Bunke. On a relation between graph edit distance and maximum common subgraph. Pattern Recognition Letters, 18(8):689–694, 1997. doi: 10.1016/S0167-8655(97)00060-3.

[61] Charles Spearman. The proof and measurement of association between two things. The American Journal of Psychology, 15(1):72–101, 1904.

[62] Zhirong Wu, Yuanjun Xiong, Stella X. Yu, and Dahua Lin. Unsupervised feature learning via non-parametric instance discrimination. In Proceedings of the IEEE Conference on Computer Vision and Pattern Recognition (CVPR), pages 3733–3742, 2018.

[63] Mathilde Caron, Piotr Bojanowski, Armand Joulin, and Matthijs Douze. Deep clustering for unsupervised learning of visual features. In Proceedings of the European Conference on Computer Vision (ECCV), pages 132–149, 2018.

[64] Mathilde Caron, Ishan Misra, Julien Mairal, Priya Goyal, Piotr Bojanowski, and Armand Joulin. Unsupervised learning of visual features by contrasting cluster assignments. In Advances in Neural Information Processing Systems, volume 33, pages 9912–9924, 2020.

[65] Robin Taylor. Simulation Analysis of Experimental Design Strategies for Screening Random Compounds as Potential New Drugs and Agrochemicals. Journal of Chemical Information and Computer Sciences, 35(1): 59–67, January 1995. ISSN 0095-2338, 1520-5142. doi: 10.1021/ci00023a009.

[66] Darko Butina. Unsupervised Data Base Clustering Based on Daylight’s Fingerprint and Tanimoto Similarity: A Fast and Automated Way To Cluster Small and Large Data Sets. Journal of Chemical Information and Computer Sciences, 39(4):747–750, July 1999. ISSN 0095-2338. doi: 10.1021/ci9803381.

