## Supplementary Information for "Our Losses, Your Gain: GPU-powered contrastive learning protocols to dissect chemical space"


#### Contents



| | | |
|---|---|---|
| **1** | **Composition of the training set** | **S2** |
| **2** | **Autoencoder architecture** | **S4** |
| **3** | **Per-GED distributions of latent distances** | **S6** |




[a] Department of Chemistry & Quantum Theory Project, University of Florida, Gainesville, Florida 32611, USA. E-Mail: quintana@chem.ufl.edu

[b] Department of Chemistry, University of California, Berkeley, California 94720, USA. E-Mail: ipickering@berkeley.edu

[c] Bakar Institute of Digital Materials for the Planet, College of Computing, Data Science, and Society, University of California, Berkeley, California 94720, USA.

* Corresponding authors

† These authors contributed equally.

### 1 Composition of the training set

Table S1 lists the size and the largest molecules of the full and of the curated datasets. Figs. S1 and S2 show the distributions of the number of heavy atoms and of the SMILES length for both sets. Fig. S3 shows the fraction of each element over the total number of heavy atoms in the curated set.

**Table S1.** Number of molecules, maximum number of heavy atoms and maximum SMILES length of the full ChEMBL set and of the curated set used for training.

| set | molecules | max. heavy atoms | max. SMILES length |
| --- | ---: | ---: | ---: |
| full | 1 502 537 | 681 | 1489 |
| curated | 1 256 335 | 35 | 104 |

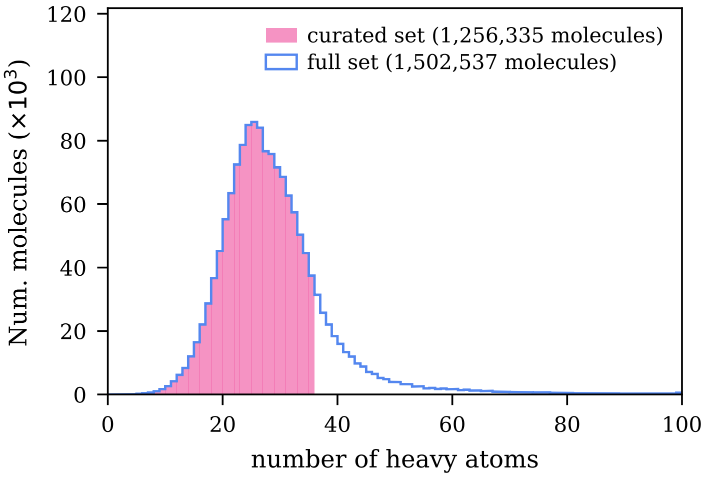


**Figure S1.** Distribution of the number of heavy atoms per molecule for the full ChEMBL set and for the curated set used for training. The horizontal axis is truncated at 100 heavy atoms; $\sim 0.8\%$ of the molecules in the full set have more heavy atoms.

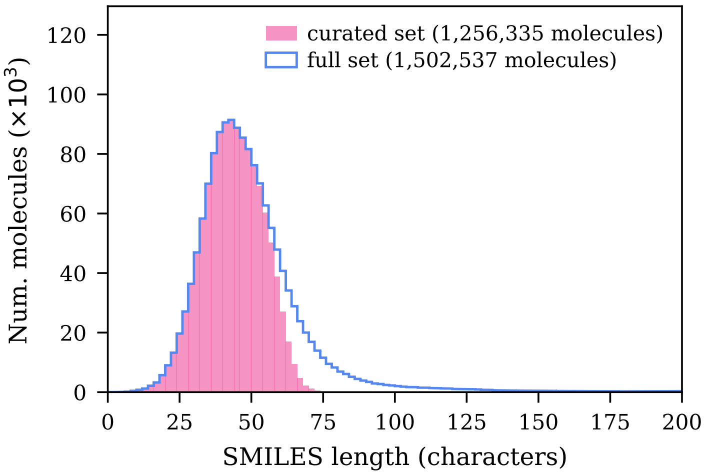


**Figure S2.** Distribution of SMILES string length for the full ChEMBL set and for the curated set used for training. The horizontal axis is truncated at 200 characters; $\sim 0.6\%$ of the molecules in the full set have longer SMILES strings.

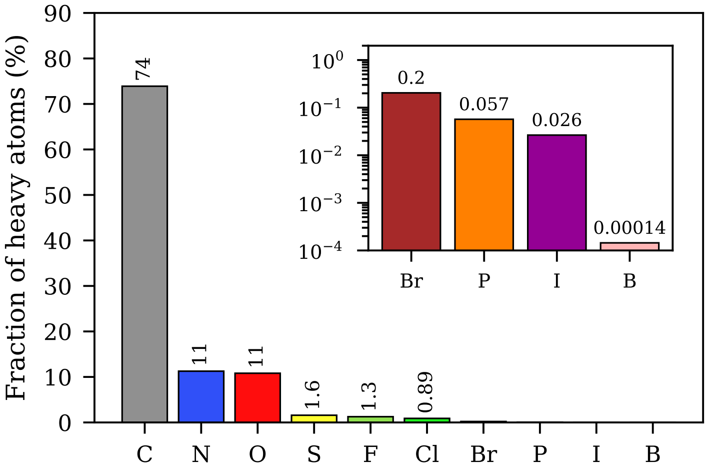


**Figure S3.** Fraction of each element over the total number of heavy atoms in the curated set used for training. The numbers above the bars give the percentages. The inset shows Br, P, I and B on a logarithmic scale.

### 2 Autoencoder architecture

All autoencoder models in this work share the same transformer architecture, implemented in `NaryCL`. SMILES tokens are mapped to $H = 256$-dimensional vectors by a learned token embedding, to which a learned positional embedding (for sequences of up to 1000 tokens) is added. The encoder and the decoder share this embedding module. The encoder is a stack of 4 transformer layers with 4 attention heads, a feed-forward dimension of 1024, GELU activations, layer normalization applied before each sub-layer (pre-LN), and no dropout. Its output is mean-pooled over the non-padding positions, linearly projected to the latent dimension $d = 32$, and normalized, so that $\mathbf{z}_i \in \mathcal{S}^{d-1}$.

The decoder projects $\mathbf{z}_i$ linearly to $122 \times H$ dimensions, which are reshaped into a sequence of 122 memory vectors of dimension $H$. This is followed by a stack of 4 transformer decoder layers, with the same hyperparameters as the encoder, which are fed these memory vectors and use cross-attention on them, and causal self-attention for the previously generated tokens. A final linear layer maps the decoder output to logits. During training the decoder input is the target sequence shifted by one token (teacher forcing). Table S2 lists the hyperparameters of the autoencoder, and Table S3 the number of parameters of each component.

**Table S2.** Hyperparameters of the autoencoder used in this work, and differences from the SALSA architecture.

| | this work | SALSA-like |
|---|---|---|
| encoder / decoder layers | 4 / 4 | 8 / 8 |
| attention heads | 4 | 8 |
| hidden dimension $H$ | 256 | 512 |
| feed-forward dimension | 1024 | 2048 |
| activation | GELU | ReLU |
| layer normalization | pre-LN | post-LN |
| positional embedding | learned | sinusoidal |
| dropout | 0.0 | 0.1 |
| latent dimension $d$ | 32 | 32 |
| memory vectors from $\mathbf{z}_i$ | 122 | 122 |
| temperature $\tau$ | 0.1 | 0.07 |
| learning rate | $10^{-3}$ | $10^{-4}$ |

Our architecture differs from SALSA in several respects. It is smaller, with half the number of layers, attention heads, hidden dimension and feed-forward dimension, and about seven times fewer parameters. It uses pre-LN layers, and is trained with a learning rate of $10^{-3}$. SALSA uses a lower learning rate of $10^{-4}$, and training diverges at larger learning rates. We hypothesize that this is due to the post-LN layers of SALSA. Our architecture uses GELU activations and learned positional embeddings, and it is trained without dropout. The SALSA “upsample” operation is replaced with a linear projection to 122 memory vectors. SALSA applies a causal mask in its encoder, while our encoder uses bidirectional self-attention. SALSA also pads all sequences to a

**Table S3.** Number of parameters of each component of the autoencoder used in this work, and of the SALSA-like configuration, for a vocabulary of 39 tokens. Only the token embedding and the output layer depend on the vocabulary size.

| | this work | SALSA-like |
| --- | ---: | ---: |
| shared embedding (tokens and positions) | 266 240 | 19 968 |
| encoder (layers and projection to $\mathbf{z}_i$) | 3 167 264 | 25 235 488 |
| decoder (projection from $\mathbf{z}_i$, layers and output) | 5 254 439 | 35 713 575 |
| total | 8 687 943 | 60 969 031 |

fixed maximum length before the encoder, and discards part of that length before the decoder. Finally, SALSA uses a fixed vocabulary, while `NaryCL` builds the vocabulary from the dataset. The `NaryCL` tokenizer considers compound `[...]` in SMILES and two-digit ring-closures as single tokens, while the SALSA tokenizer is character-level, except for *Br* and *Cl* which are parsed as single tokens by both tokenizers.

We also trained models with the exact SALSA configuration, with the same number of parameters, and found no improvement in any metric with respect to the architecture described above. Parameter-matched models that include the modifications introduced in this work (pre-LN layers, GELU activations, learned positional embeddings and no dropout) did not show improvements either. We conclude that model capacity is not a limiting factor for this dataset. In addition, training with the SALSA architecture is unstable in *bfloat16* precision, and its convergence is significantly slower.

### 3 Per-GED distributions of latent distances

Figs. S4–S12 reproduce, one histogram at a time, the distance distributions that are overlaid in Figs. 3 and 4 of the main text. Each histogram collects the 5000 distances between the anchors and their n-mutants at a single GED. They are included here because the overlaid versions in the main text, while much more compact, necessarily hide the detailed shape of the individual distributions, in particular the long right tails of the 1-GED distributions.

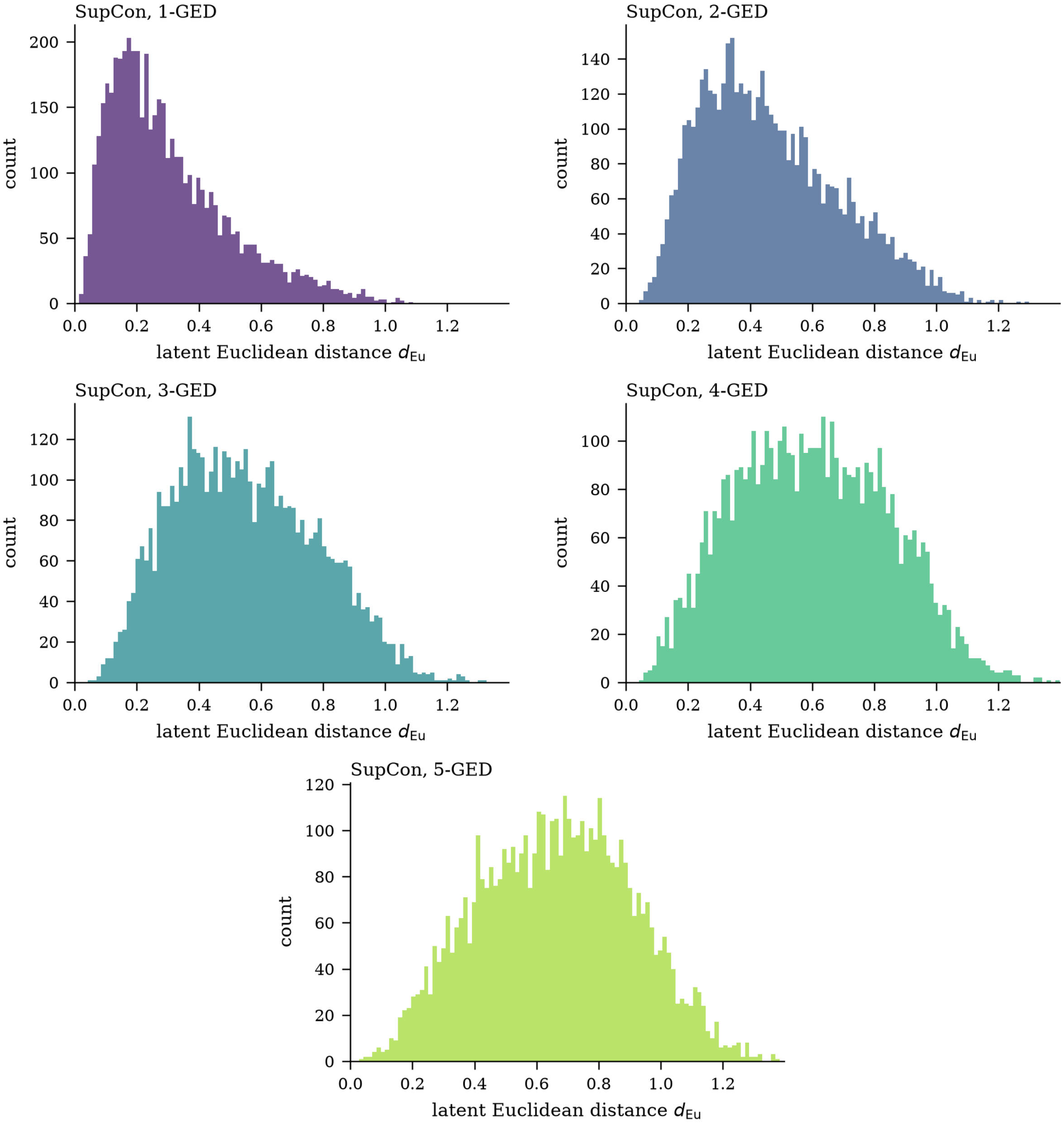


**Figure S4.** Distributions of latent Euclidean distances per GED, for the `SupCon` model, trained with the contrastive loss only.

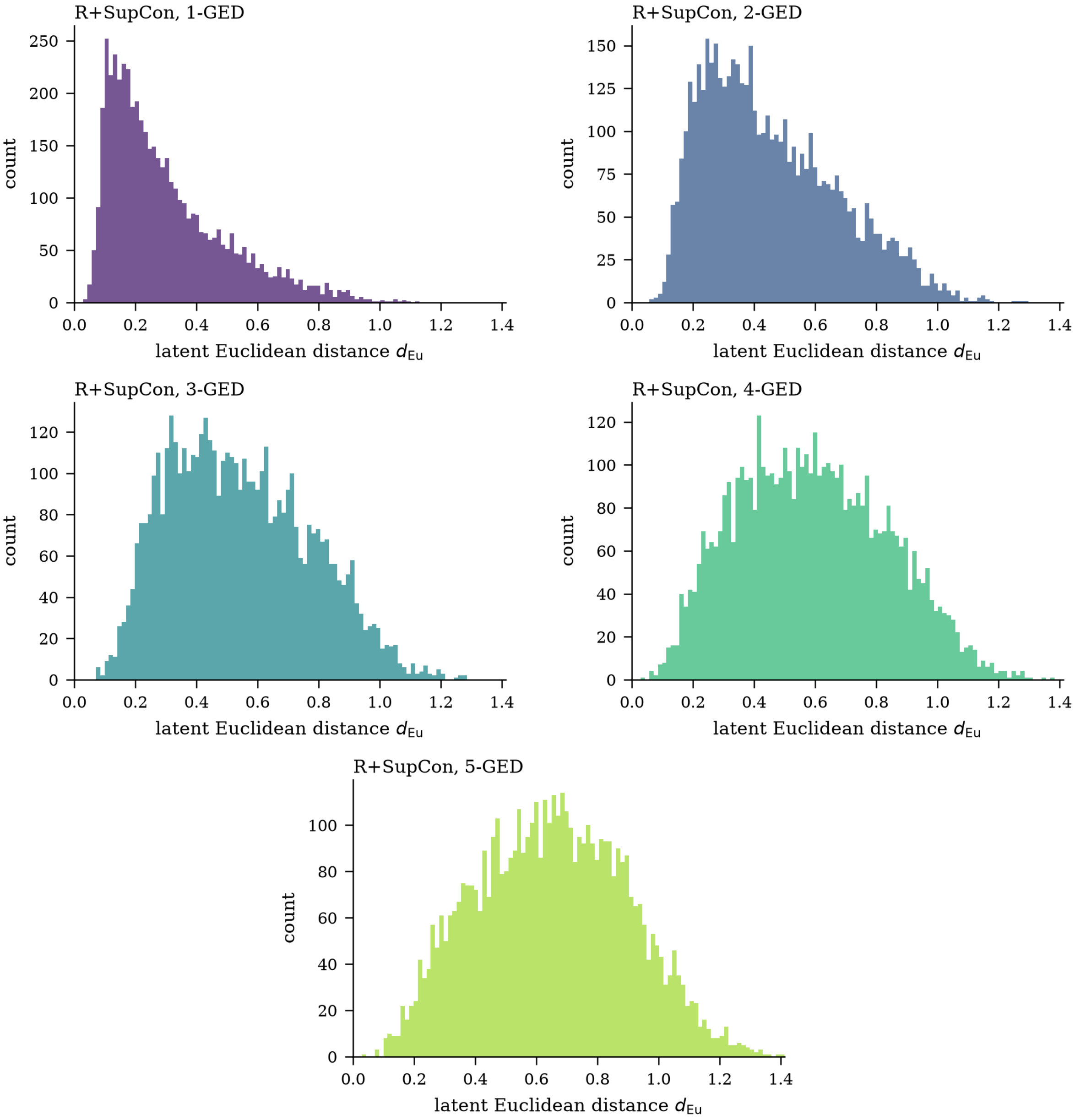


**Figure S5.** As Fig. S4, for the `R+SupCon` model, trained with both the contrastive and the reconstruction losses.

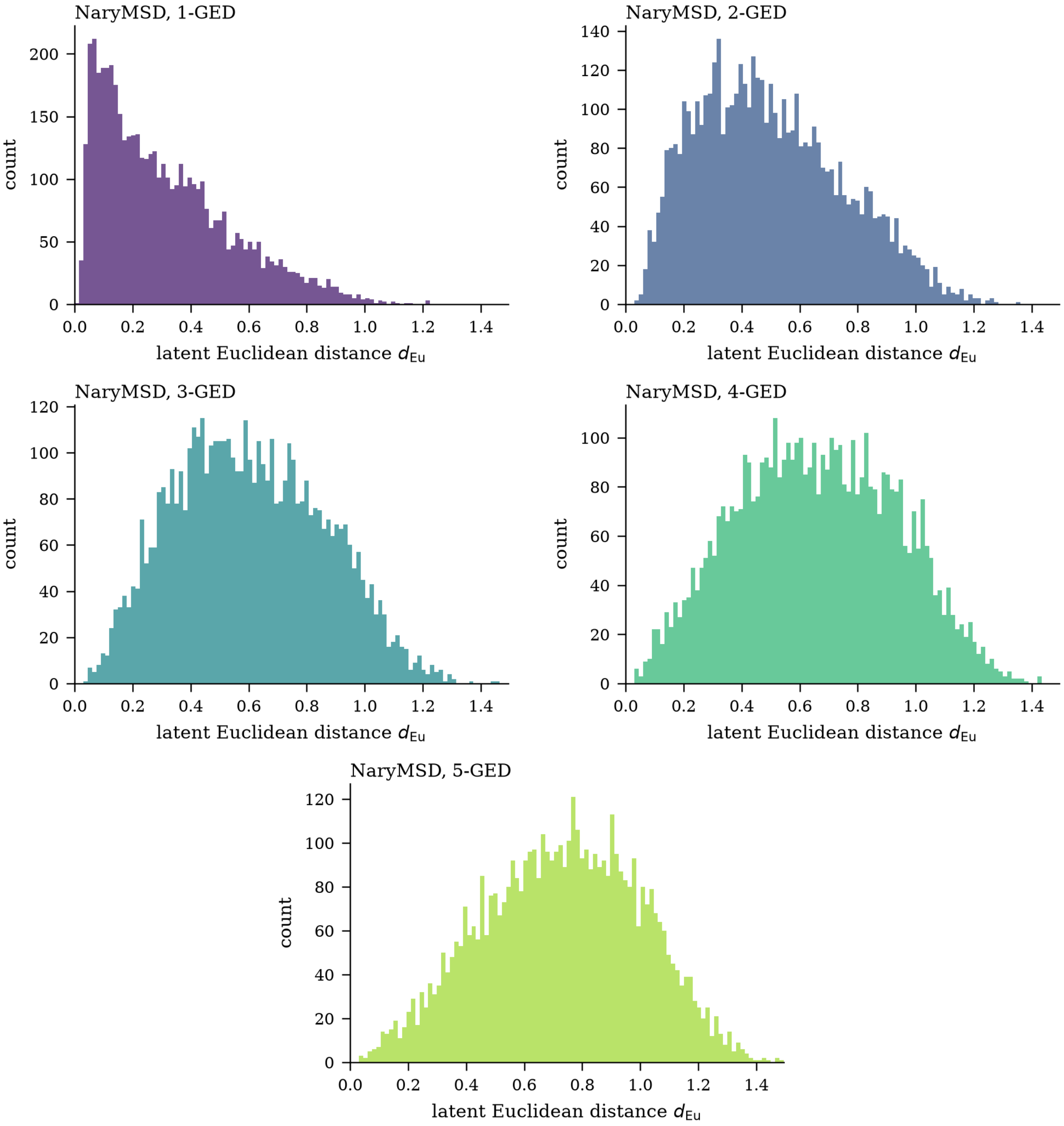


**Figure S6.** As Fig. S4, for the `NaryMSD` model, trained with the contrastive loss only.

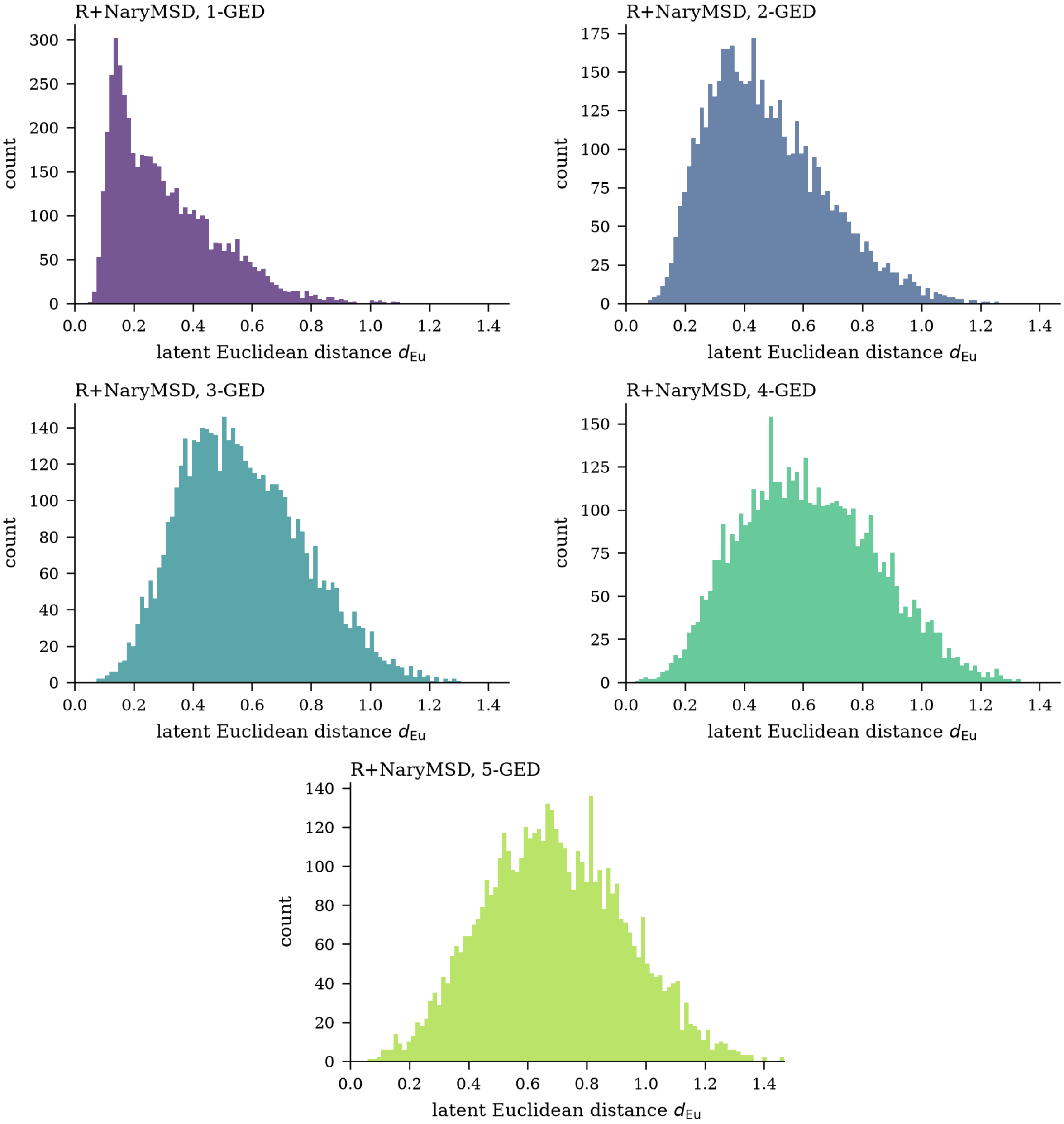


**Figure S7.** As Fig. S4, for the `R+NaryMSD` model, trained with both the contrastive and the reconstruction losses.

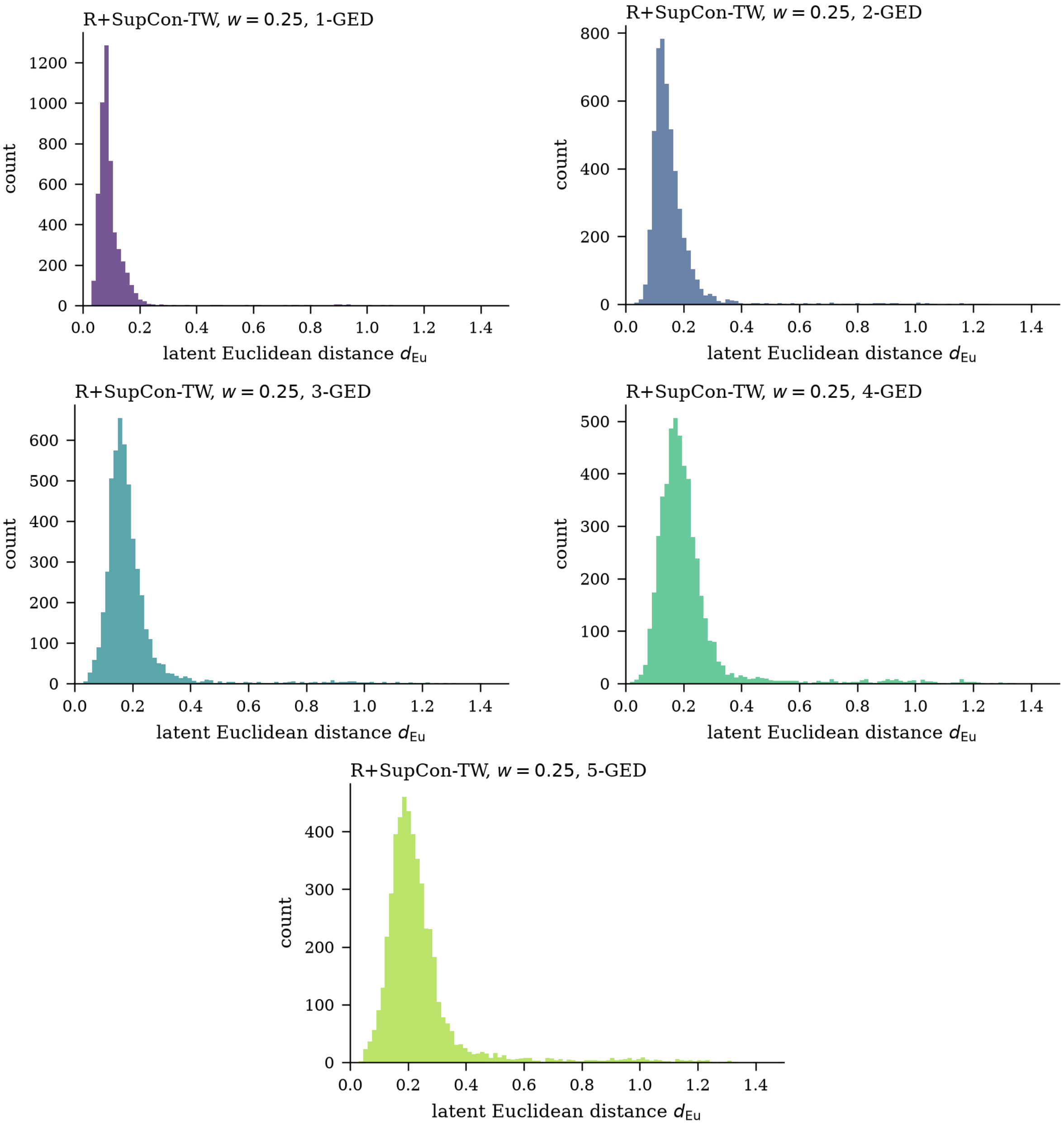


**Figure S8.** As Fig. S4, for the Tanimoto-weighted `R+SupCon-TW` model at a Tanimoto weight of $w = 0.25$.

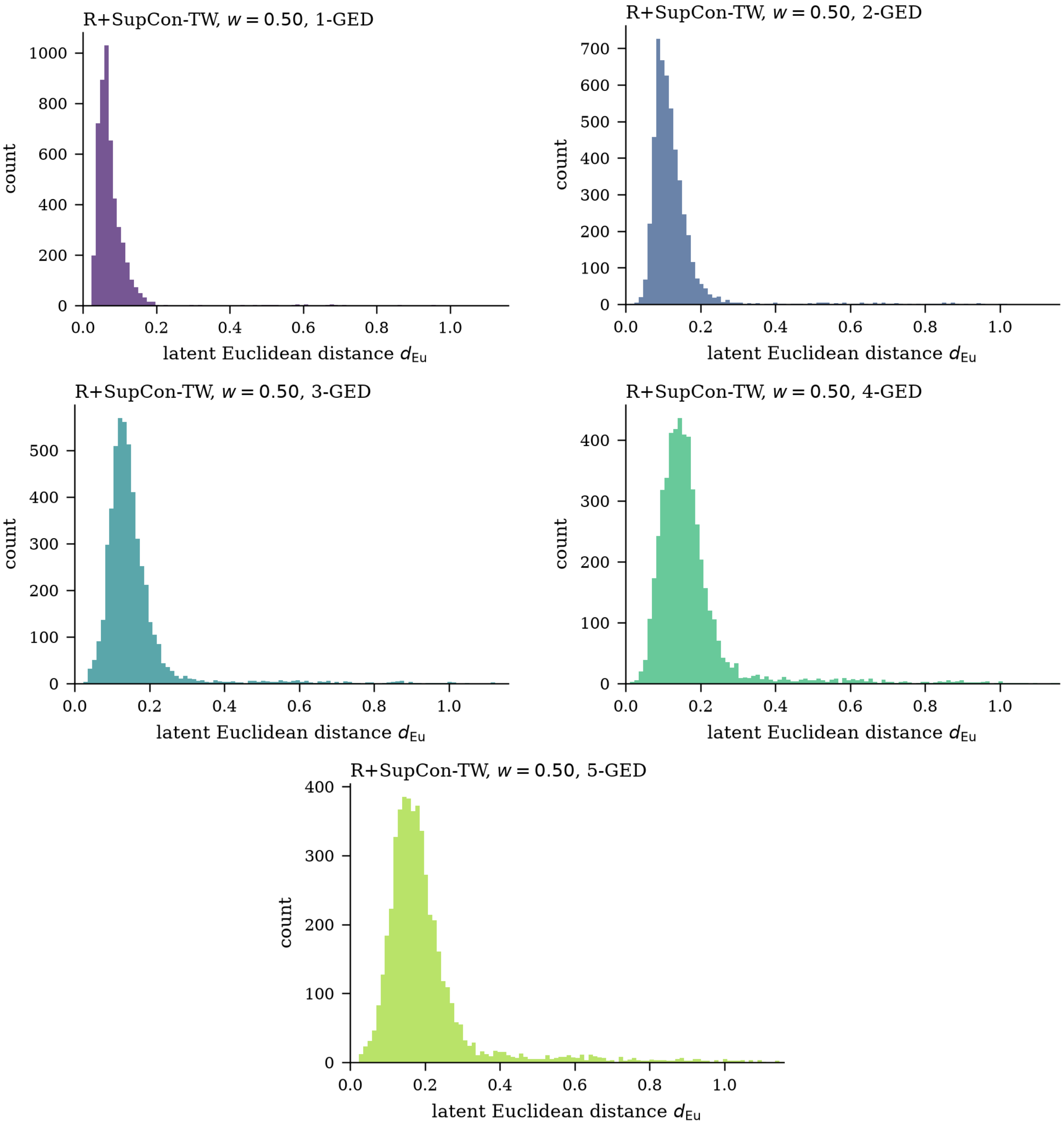


**Figure S9.** As Fig. S4, for `R+SupCon-TW` at a Tanimoto weight of $w = 0.50$.

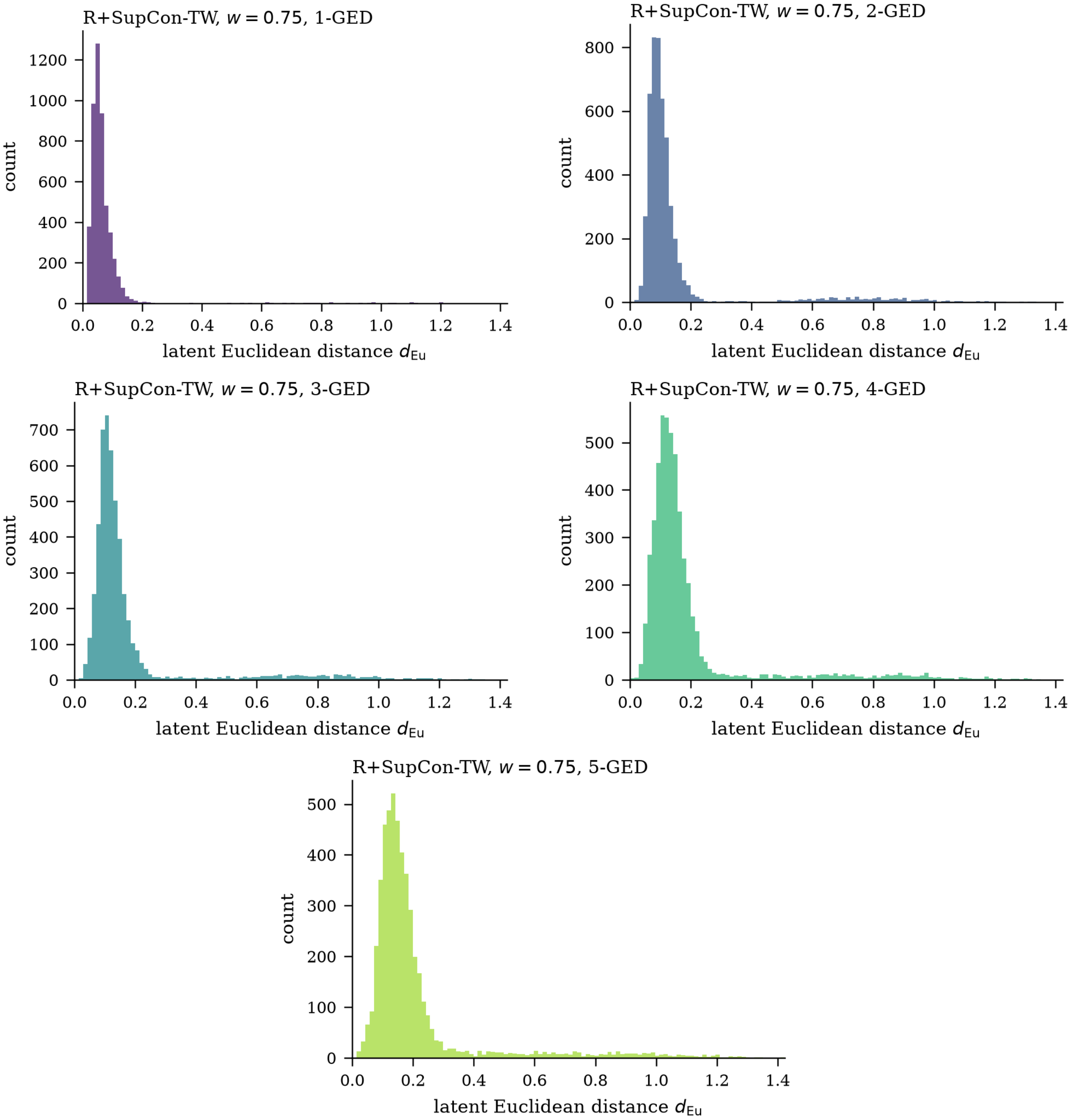


**Figure S10.** As Fig. S4, for `R+SupCon-TW` at a Tanimoto weight of $w = 0.75$.

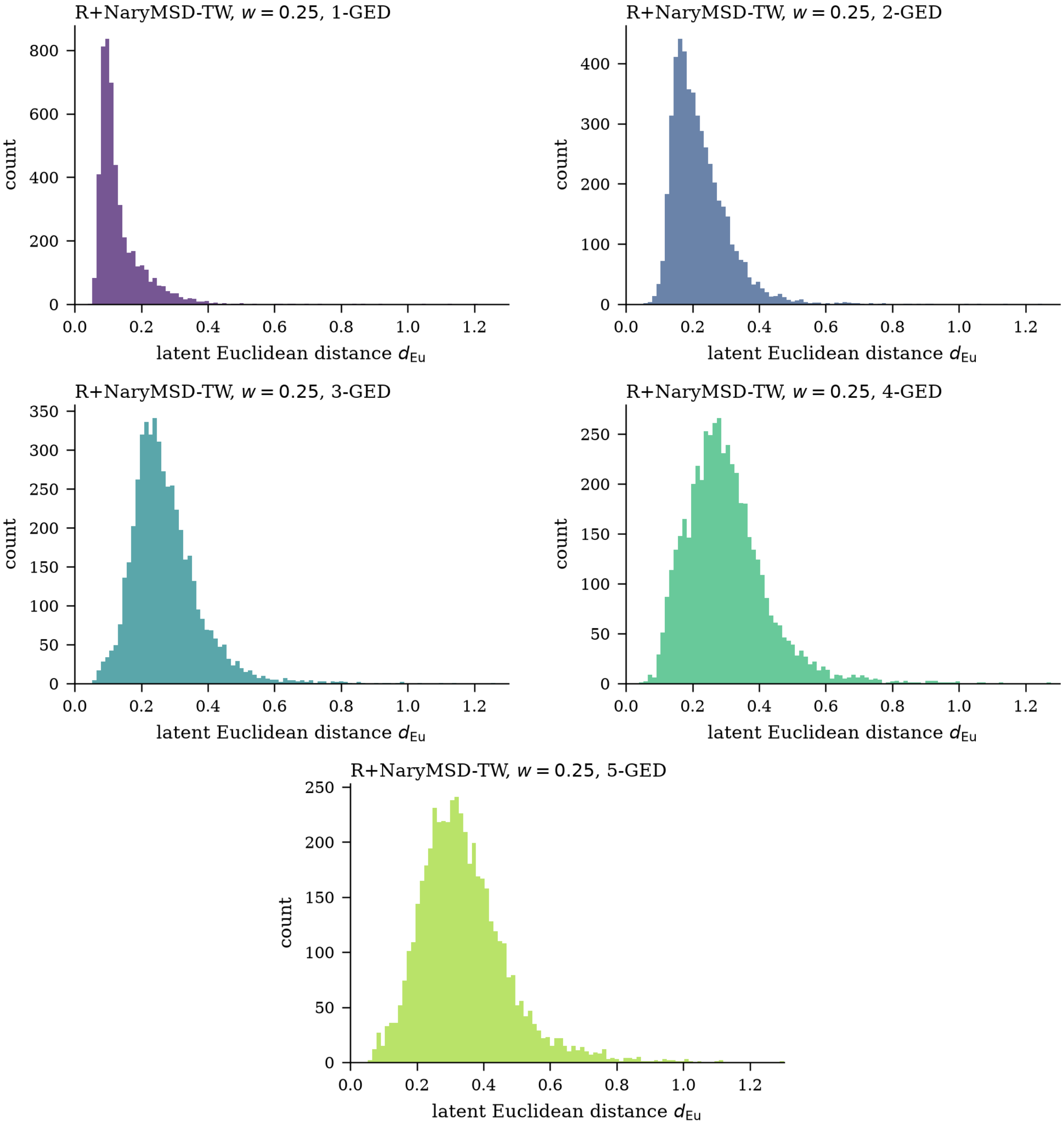


**Figure S11.** As Fig. S4, for the Tanimoto-weighted `R+NaryMSD-TW` model at a Tanimoto weight of $w = 0.25$.

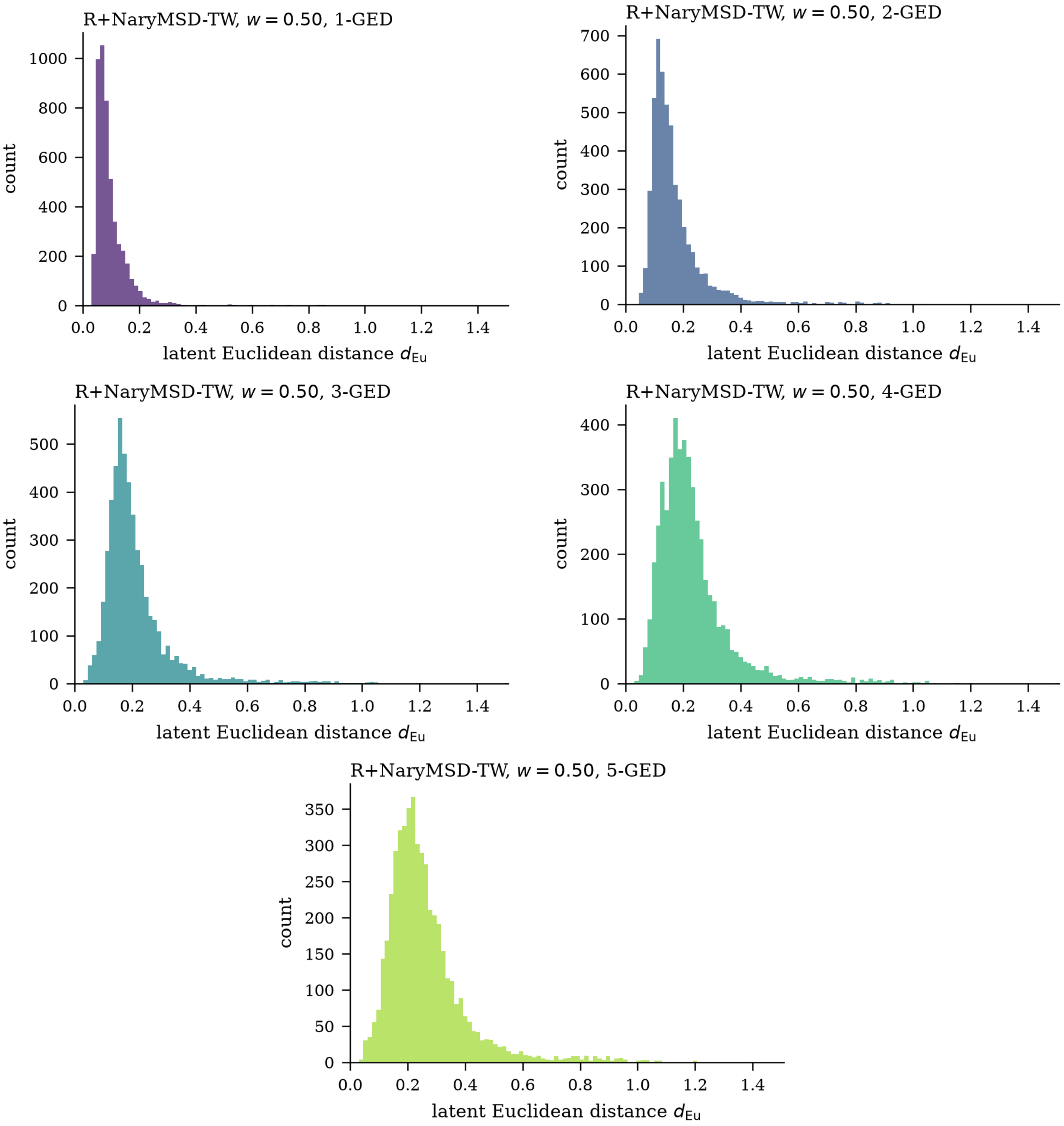


**Figure S12.** As Fig. S4, for `R+NaryMSD-TW` at a Tanimoto weight of $w = 0.50$.
